# Unified neural attractor network for integrating position and orientation

**DOI:** 10.64898/2026.12.23.776432

**Authors:** Deven Shidfar, Khanh Dao Duc, Manu S. Madhav

## Abstract

Place cells and head-direction cells of the brain encode an animal’s position and heading. Path integration updates both by accumulating self-motion cues. Self-motion is sensed in an egocentric (body-fixed) frame, but the map it updates is allocentric (world-fixed), so the update requires each movement to be transformed using the current heading. Most continuous attractor models hold position and heading in separate networks and perform this transformation outside its recurrent connections. Yet conjunctive cells in medial entorhinal cortex and parasubiculum are tuned jointly to both, and what such a joint code offers is not well understood. Here we introduce LieCAN, a putative continuous attractor network on the joint pose. It is defined on the special Euclidean group SE(2), the native structure of planar poses. This gives a natural way to perform the egocentric-to-allocentric transformation within the recurrent connections of one network: each neuron’s connection offset rotates with its own heading, so body-frame velocity moves the activity bump in the correct world direction. We show LieCAN forms a stable bump, holds position and heading without external input, and path integrates with accuracy comparable to a decoupled network of separate position and heading attractors. Because position and heading share one attractor, a single path integration gain, which sets bump movement per unit velocity, scales both together. The two therefore recalibrate together, as reported for place and head-direction cells, whereas a decoupled network’s weakly coupled gains drift apart under noise. Position and heading are also coupled in their uncertainty, since heading noise during forward movement bends the distribution of endpoints into a curved, ‘banana’ shape. Since LieCAN’s connectivity is defined on SE(2), its bump can encode this uncertainty in its shape. LieCAN can thus integrate egocentric velocity, show coupled recalibration, and represent uncertainty in pose.

## Introduction

The mammalian temporal lobe has neurons tuned to distinct components of an animal’s spatial environment. For instance, place cells in the rodent hippocampus fire at particular locations (*x, y*), largely independently of heading [1, 2]. Head-direction cells encode orientation *θ* largely independently of position [3]. Grid cells of the medial entorhinal cortex activate at spatially periodic locations in the plane [4]. These neurons are thought to be part of a unified spatiotemporal representation system in the brain [5], termed the ‘cognitive map’ [6]. Some neurons have joint or conjunctive coding. Place-by-direction cells in the pre- and parasubiculum fire as a function of the full position and orientation, termed pose (*x, y, θ*) [7], and the deep layers of medial entorhinal cortex (MEC) contain grid-by-head-direction cells [8].

Aside from maintaining a stable representation of the pose of the animal, a central computation in these regions is *path integration*, the update of pose by accumulating velocity cues generated through self-motion, such as optic flow, vestibular cues and proprioceptive cues [9, 10]. After the discovery of grid cells [4], McNaughton et al. [11] proposed that MEC performs path integration, with conjunctive grid-by-head-direction cells shifting grid activity in their preferred directions. Every model that performs path integration on the cognitive map must solve a fundamental problem. Self-motion is sensed *egocentrically*, i.e. in a body-fixed frame, whereas place and grid cells are tuned to position in an *allocentric*, world-fixed frame. Figure 1A illustrates the problem: whereas the allocentric pose (*x, y, θ*) needs to be updated by increments *dx, dy* and *dθ* with respect to the world frame, the animal senses linear movements *dx*_*b*_ and *dy*_*b*_ with respect to its own body. The angular movement *dθ* is the same in both egocentric and allocentric coordinates (in 2D movement, but not in 3D). Each increment must therefore be transformed from egocentric to allocentric coordinates before it can update the map. Specifically, this transformation takes the form:

**Fig 1.**
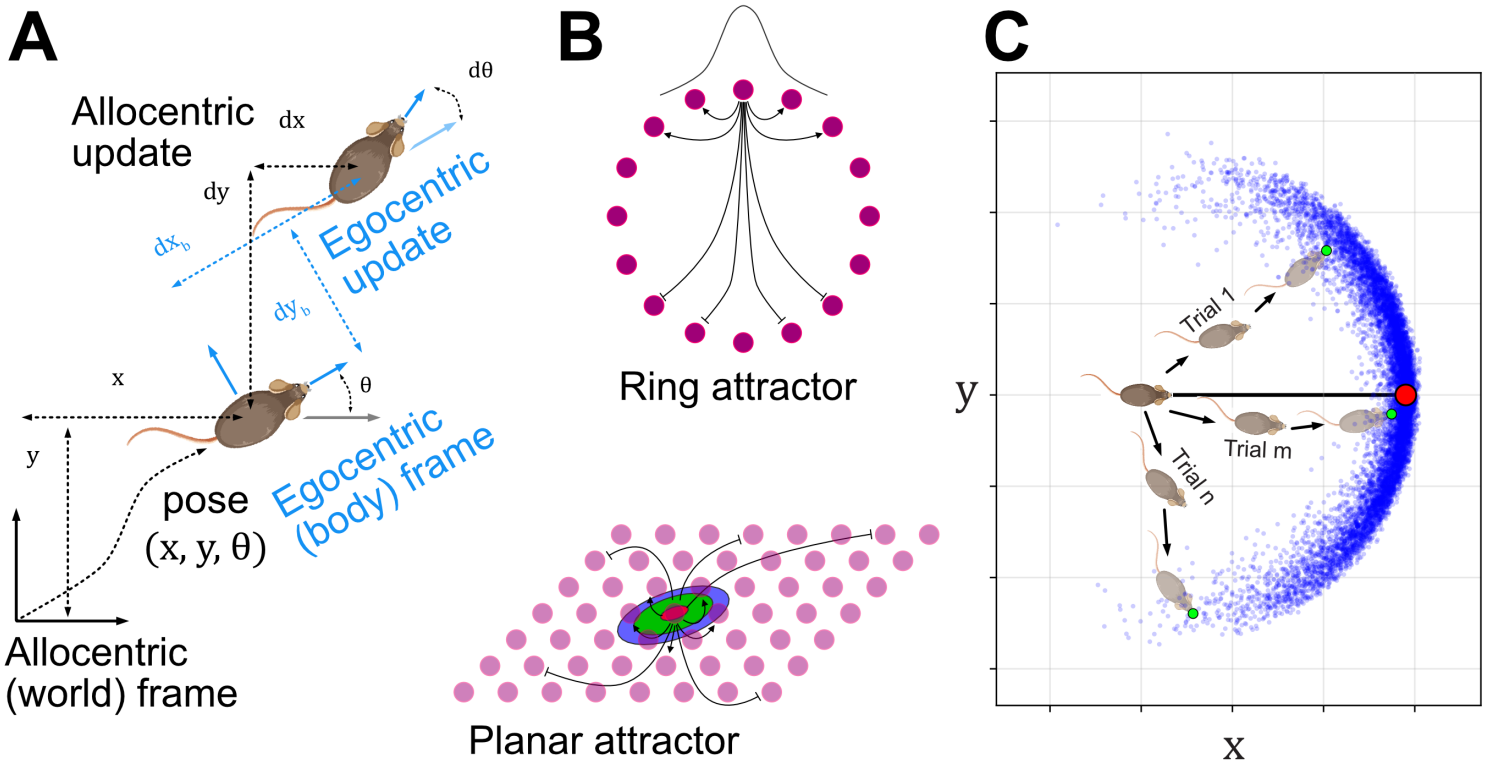
Challenges. (A) An animal’s pose (*x, y, θ*) is expressed in an allocentric (world-fixed) frame, while self-motion is sensed egocentrically in the body frame. Path integration must convert each egocentric velocity increment (*dx, dy, dθ*) into an allocentric update. This conversion depends on the current heading *θ*. (B) 2D heading and position can be represented by a ring attractor (top) and planar sheet attractor (bottom) networks respectively, where neurons excite nearby neurons and inhibit further out. Stable ‘bumps’ of activity form in these networks - we seek to combine these networks into a single position-orientation (pose) attractor. (C) Endpoint distribution of forward motion under heading noise across repeated trials. Heading noise during translation couples lateral displacement with heading, so the endpoint distribution bends in the plane into a ‘banana’ shape.

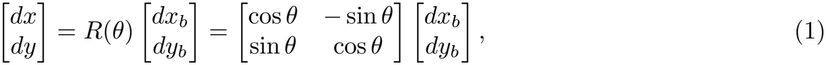

where *R*(*θ*) is the rotation matrix that signifies the operation of rotation by the angle *θ*, aligning the egocentric coordinates back to the world coordinates. Thus, the transformation between egocentric and allocentric movement is ‘gated’ by the current orientation. Where and how this frame transformation happens in the brain is not fully understood.

Continuous attractor networks (CANs) are a standard model of neural pose representation and path integration [12–15]. Recurrent connectivity between neurons in the network holds a localized ‘bump’ of activity, and an asymmetry gated by velocity input moves it. Most CAN models hold position and heading in separate populations, e.g. a sheet attractor and ring attractor, and perform the frame transformation outside the recurrent connectivity (Fig. 1B). In the model of Samsonovich and McNaughton [16], a head-direction network gates direction-specific units that shift the place-cell bump. In grid-cell models, each neuron’s drive is the projection of an allocentric velocity onto its preferred direction [13, 14]. Other models take input already in allocentric coordinates [17, 18]. In each case, heading reaches the spatial attractor as an input rather than as part of its state. With separate attractors, at every time step, heading must be read out from one population and combined multiplicatively with velocity. And if that input is lost or corrupted, the attractor cannot correct the direction of its update.

Separate populations also make it hard to relate position and heading, which some computations require. In recent years it has been shown that we can provide conflicting sensory cues to alter the path integration ‘gain’ in rodents [19, 20]. The gain relates the velocity input to the position update, i.e. what amount of movement a unit velocity cue signifies. More recently, Jayakumar et al. [21] found that the place cell gain and the head direction gain recalibrate together. This introduces two possibilities - these are two separate networks who have an additional mechanism to keep their gains synchronized, or there is a single effective position-orientation network that operates under a single gain, and is able to path integrate efficiently. The first objective in this paper is to lay out a putative structure for such a network.

Recently, it was also shown that ring attractor models could theoretically represent uncertainty in heading through the amplitude of the bump [22]. Experiments in the *Drosophila* ring attractor network showed that the bump changes shape and amplitude with cue reliability [23]. We asked whether uncertainty could be encoded in an attractor network representing 2D place and head direction together. A well known fact in robotics is that a robot driven straight ahead with noisy wheel speeds ends in a curved, ‘banana’-shaped distribution of positions (Fig. 1C). Long et al. [24] showed that this distribution is poorly described by a Gaussian in Cartesian (*x, y, θ*) coordinates (in Euclidean space) as heading uncertainty grows. However, a Gaussian in the native structure of 2D poses, the Special Euclidean group *SE*(2), describes this shape well. As our second objective, we asked whether an attractor network that combines place and head direction can directly encode this heading uncertainty in its bump shape, giving a potential model of how the kind of uncertainty encoding seen in the ring attractor in the *Drosophila* might extend to planar navigation.

Here we describe the structure of a continuous attractor on the joint pose that both path integrates, is able to encode coupled noise structure in its bump structure, and resolves some issues with having decoupled networks of position and heading. In our model, the egocentric-to-allocentric transformation is encoded in the asymmetry of the recurrent connections themselves - each neuron’s offset rotates with its own heading, allowing body-frame velocity to move the bump in the correct world direction, unlike decoupled networks. Further, heading becomes a coordinate of the attractor and inherits its stability. We also find that a single gain scales position and heading together, and we are able to represent uncertainty in all three coordinates, such as the “banana” distribution.

We call this model *LieCAN*, after Lie (pronounced “Lee”) groups that are also topological manifolds, which networks of this type can represent. We first show that, driven only by egocentric velocity, a LieCAN on *SE*(2) retains the core properties of a planar path integrator. It forms a stable bump, holds position and heading without input, and path integrates with accuracy comparable to a decoupled position + orientation network. We then show that it can directly path integrate egocentric velocity signals. A single gain keeps the LieCAN position and heading matched during noisy recalibration, whereas the decoupled network’s weakly coupled gains drift apart. The LieCAN bump can also take curved shapes, which a Euclidean kernel of similar covariance cannot. This framework also naturally extends to *SE*(*n*), and in particular to *SE*(3), the group of three-dimensional rigid motions. Bats navigate volumetrically and have spatial coding similar to that of two-dimensional navigating mammals: place cells in the Egyptian fruit bat tile three-dimensional space nearly isotropically [25], and presubicular head-direction cells encode all three Euler angles of head orientation, yaw, pitch, and roll [26].

LieCAN is therefore a more *general* path integrator: it maintains core properties of continuous attractors while also representing relationships between position and heading that separate populations cannot. Holding competing pose hypotheses is another such benefit of a joint state [27]. If conjunctive cells form such an attractor, their population activity may take curved, non-elliptical shapes as pose uncertainty grows. While this model is inspired by recent results and is biologically plausible, we do not claim that a unified attractor is how the mammalian brain represents and integrates spatial information.

## Results

The construction of the LieCAN model is presented in Sec. “LieCAN model”. Briefly, each neuron is assigned a pose *g* = (*x, y, θ*) ∈ *SE*(2) (Fig. 2A), and maintains a recurrent connectivity to its neighbors based on a kernel that takes the form of a Gaussian on *SE*(2) (Sec. “Connectivity kernel”). The network represents the animal’s pose as a bump of activity on this network of connected neurons, and the bump moves through *SE*(2) as the animal moves (Fig. 2B, C). Following the Manifold Attractor Direct Engineering (MADE) construction [28], the network is built from six sub-networks (Fig. 2D). There is one ± pair for each direction of motion: forward translation, lateral translation, and rotation. Each pair receives one component of the body-frame velocity (Fig. 2A), and displaces its connections along the positive or negative direction of this velocity. The activity of the network is the average across the six sub-networks. The directed asymmetry of the sub-networks induces an asymmetry in the averaged activity, causing the bump to be shifted in the appropriate directions when the sub-networks receive velocity input.

**Fig 2.**
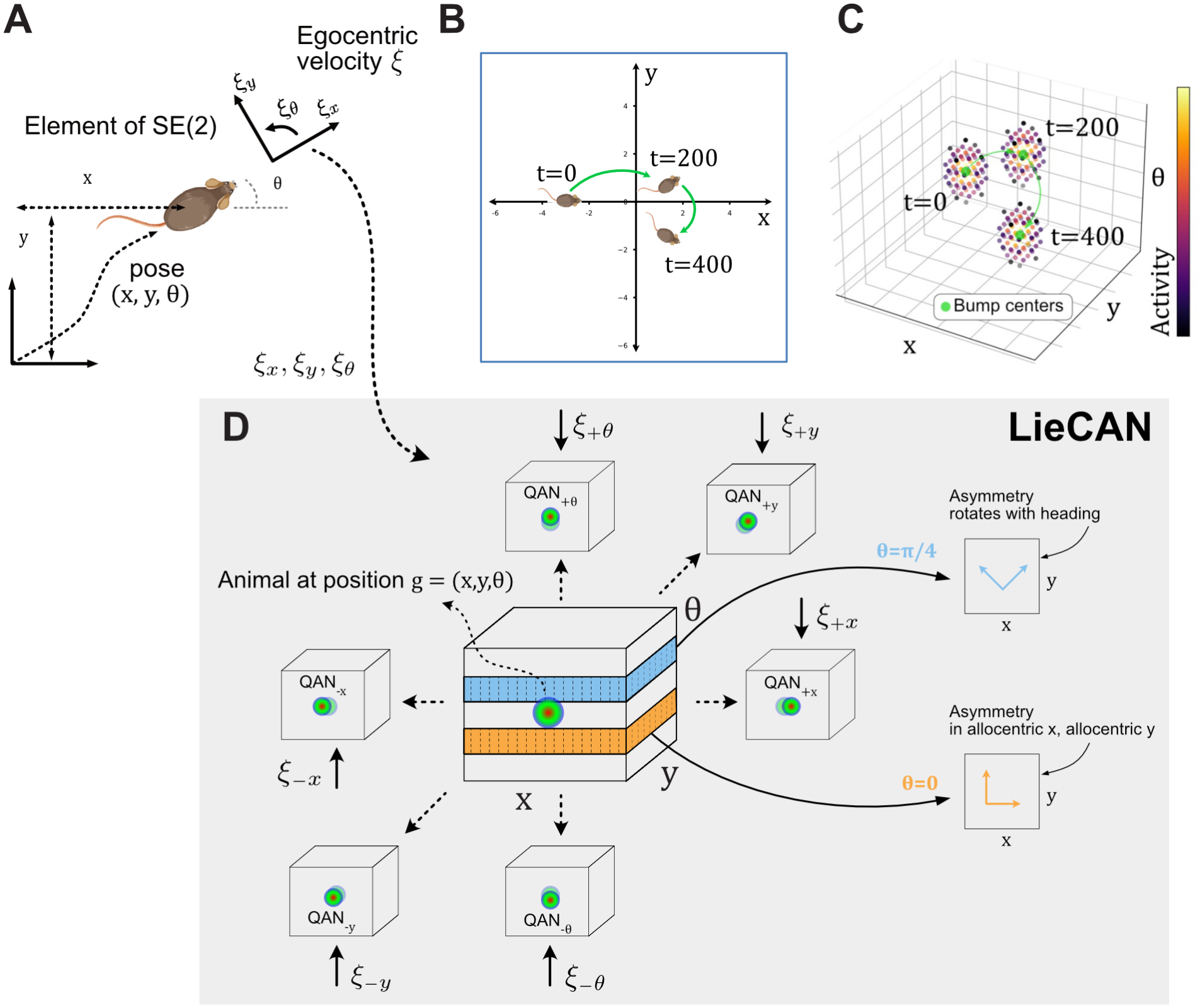
(A) An animal at pose (*x, y, θ*) moves with an egocentric velocity ***ξ*** = (*ξ*_*x*_, *ξ*_*y*_, *ξ*_*θ*_). **(B)** When the pose moves through a trajectory over time, **(C)** its pose representation in *SE*(2) must have an activity bump that tracks the true pose in all three coordinates. Color represents strength of activity and green dots are the centre of each bump. **(D)** LieCAN accomplishes this by representing pose on *SE*(2) and rotating its connectivity offsets with heading. Forward translation, lateral translation and heading rotation inputs each drive a pair of sub-networks, each with the recurrent connectivity offset along the respective direction. Together the sub-networks form LieCAN, which in effect have asymmetric connections that rotate appropriately with the heading direction *θ*.

### Stability of LieCAN

A continuous attractor on SE(2) should converge to a single localized bump, hold that bump without velocity input, and return to a bump of the same shape once velocity input is removed [15, 17, 28]. The resting location should be set by the state’s recent history, so that resting states form a continuous family along SE(2). The MADE framework shows that a network of this form settles to a localized bump when its kernel meets certain conditions [28]. In S3 Appendix we show that LieCAN’s kernel meets these conditions. We further tested the attractor properties numerically.

We drew *M* = 250 initial poses uniformly from *x* ∈ [−2, 2], *y* ∈ [−2, 2] and *θ* ∈ (−*π, π*), and placed a point bump at each initial pose, with radius 0.1 times the maximum manifold distance. The parameters used are given in Sec. “Stability of the bump experiments” and Table A. Each trial had three phases. In the first phase, LieCAN ran with zero velocity input for at most *T* = 400 steps. At each step we recorded the change in net activity,

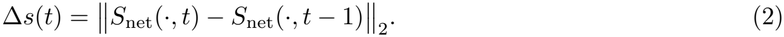

Convergence was declared at the first time *T*_conv_ at which Δ*s*(*t*) *< ϵ*_conv_ = 5 × 10^−3^ for 10 consecutive steps. In the second phase we applied a constant body-frame velocity ***ξ*** = (0.01, 0, 0) for 50 steps. This commands a translation of length 0.5 along the heading direction. In the third phase, we removed the input and let the network settle again under the same criterion as phase 1.

At each settled state we decoded the bump centre *g*^∗^ and measured the activity-weighted root-mean-square width of the bump in (*x, y, θ*), *ρ*_*xyθ*_ (Eq (26)). We also measured the decoded travel distance and the signed angle between the displacement and the commanded direction (Sec. “Stability of the bump experiments”).

#### Convergence from random initial conditions

LieCAN converged in all 250 trials. The mean convergence time was *T*_conv_ = 40.14 ± 0.08 steps (mean ± sem; range 37–42). The activity settled onto a compact bump centred at the seed pose (Fig. 3A shows a representative trial). The settled pose stayed with the initial pose. The decoded centre moved a mean distance of 0.0178 ± 0.0007 from the seed (maximum 0.054). The decoded heading changed by −0.015 ± 0.022 degrees. These resting states did not move significantly from the seed (one-sample t-test against zero; *xy* : *p* = 0.40, *θ* : *p* = 0.49). The resting location is therefore inherited from the initial condition. This is the behaviour expected of a continuous family of stationary states on SE(2). The settled bump had a width of *ρ*_*xyθ*_ = 1.02981 ± 0.00003.

**Fig 3.**
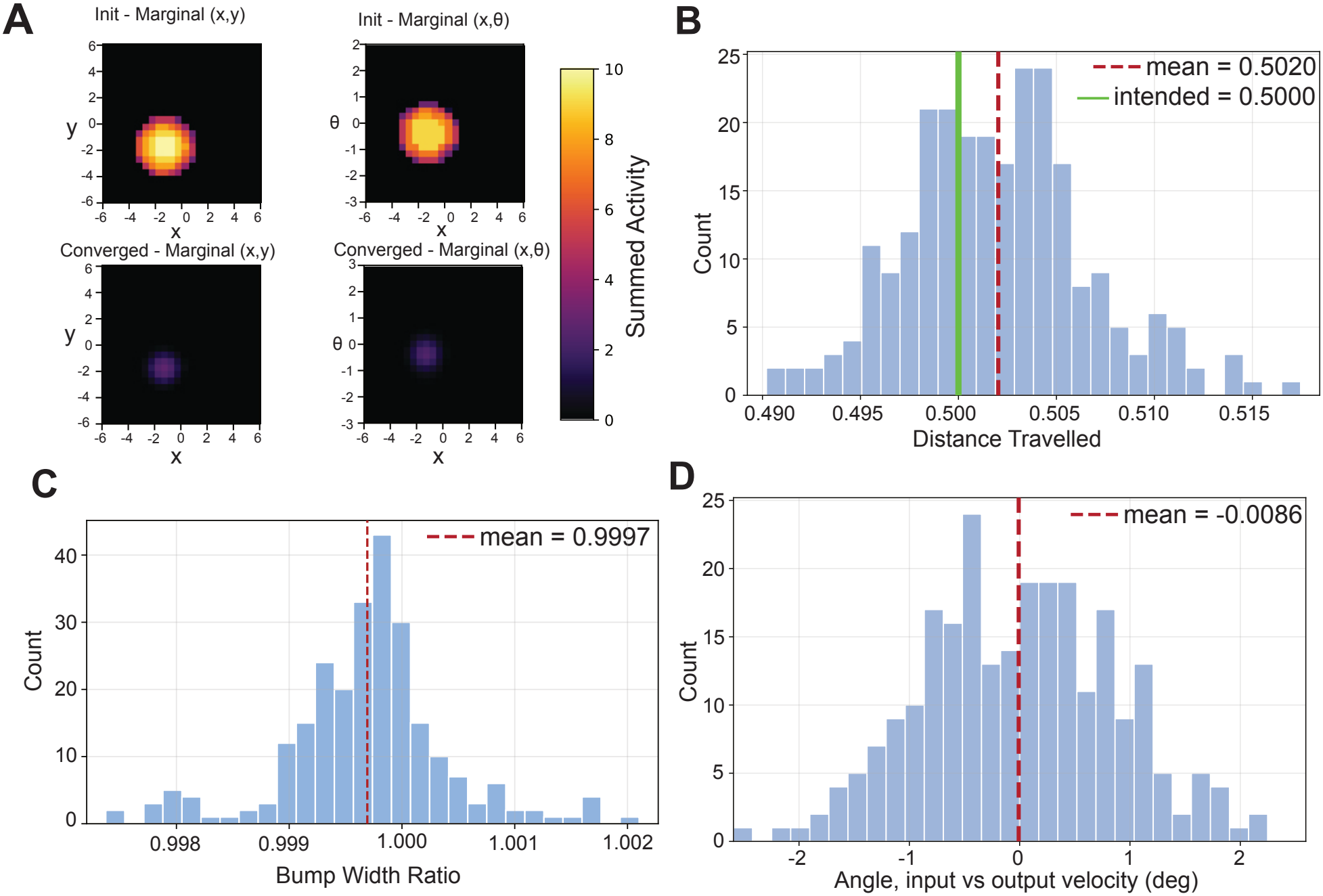
LieCAN relaxes to a stable bump and recovers it after a body-frame translation. (A) One example trial. Activity summed onto the (*x, y*) and (*x, θ*) planes at initialization (top) and after convergence with zero velocity input (bottom). (B)–(D) Distributions over *M* = 250 random initial poses, after a 50-step forward input. Dashed red lines mark the mean. (B) Decoded distance travelled. The green line marks the commanded distance 0.5. (C) Ratio of the bump width *ρ*_*xyθ*_ after re-settling to the width before the input. (D) Signed angle between the 50-step commanded direction and the decoded displacement after the 50-step sustained velocity input (in degrees).

#### Recovery after a body-frame velocity input

After the velocity input, LieCAN converged again in all 250 trials. Re-convergence was faster than the initial formation of the bump, *T*_conv_ = 10.44 ± 0.03 steps (range 10–11). The activity was already localized and only had to relax once the drive stopped.

The decoded displacement matched the command to within 0.4% on average. The mean distance travelled was 0.5020 ± 0.0003 against the commanded 0.5 (Fig. 3B; one-sample t-test against 0.5, *p* = 3.9 × 10^−11^). The mean absolute distance error was 0.0039 (max 0.017).

The bump width was preserved to within 0.03% on average. The width after re-settling was *ρ*_*xyθ*_ = 1.02949 ± 0.00003. The change from the pre-drive width was negligible (−0.000317 ± 4.7 × 10^−5^, range −0.0026 to 0.0021; Fig. 3C; one-sample t-test against 0, *p* = 7.8 × 10^−11^).

The direction of travel followed the heading of the resting bump. The mean angle between commanded and decoded directions was −0.009 ± 0.056 degrees (Fig. 3D; one-sample t-test against 0, *p* = 0.88). In 245*/*250 trials (98%) it lay within 2 degrees, and the largest was 2.59 degrees. Heading was held during the pure forward input. The mean change in decoded heading was 0.007 ± 0.014 degrees, and the mean absolute change was 0.16 degrees (maximum 0.59 degrees).

A short body-frame translation therefore moves the bump along the heading that the bump encodes, leaves its width intact, and is followed by a rapid return to a stationary state at the new pose. All of these results point to LieCAN being a continuous attractor network on SE(2).

### LieCAN path integrates body-frame velocity

Since the offsets of LieCAN rotate with each neuron’s heading, the recurrent connectivity carries out the egocentric-to-allocentric transformation (Fig. 2D). Body-frame velocity input moves the bump in the world direction set by the current heading state in SE(2) (S2 Appendix). We tested whether this holds over long, noisy trajectories, and compared LieCAN (Sec. “LieCAN model”) with a decoupled position-orientation CAN (Sec. “Decoupled CAN”) that must rotate velocity using a separately decoded heading. Each trial began from a settled bump, as in the stability experiments, and each network was then driven for *T* = 400 steps.

The decoupled CAN has a planar attractor for position and a ring attractor for heading. Body velocity is rotated into world coordinates before it enters the plane. We ran it in two conditions on the same trajectories. In the *ring-heading* condition, the rotation uses the heading decoded from the ring attractor of the decoupled CAN. In the *true-heading* condition, it uses the heading of the trajectory. This latter condition is ideal and not realistic, as the network does not have access to the true heading. Velocity gains and offsets for both networks are given in Table C.

We generated *n* = 200 trajectories on *SE*(2), each a slow forward walk with a small constant turn and independent noise on all three velocity components (Fig. 4A). The error at time *t* is the planar distance between the decoded position *p*^∗^(*t*) and the true position *p*(*t*),

**Fig 4.**
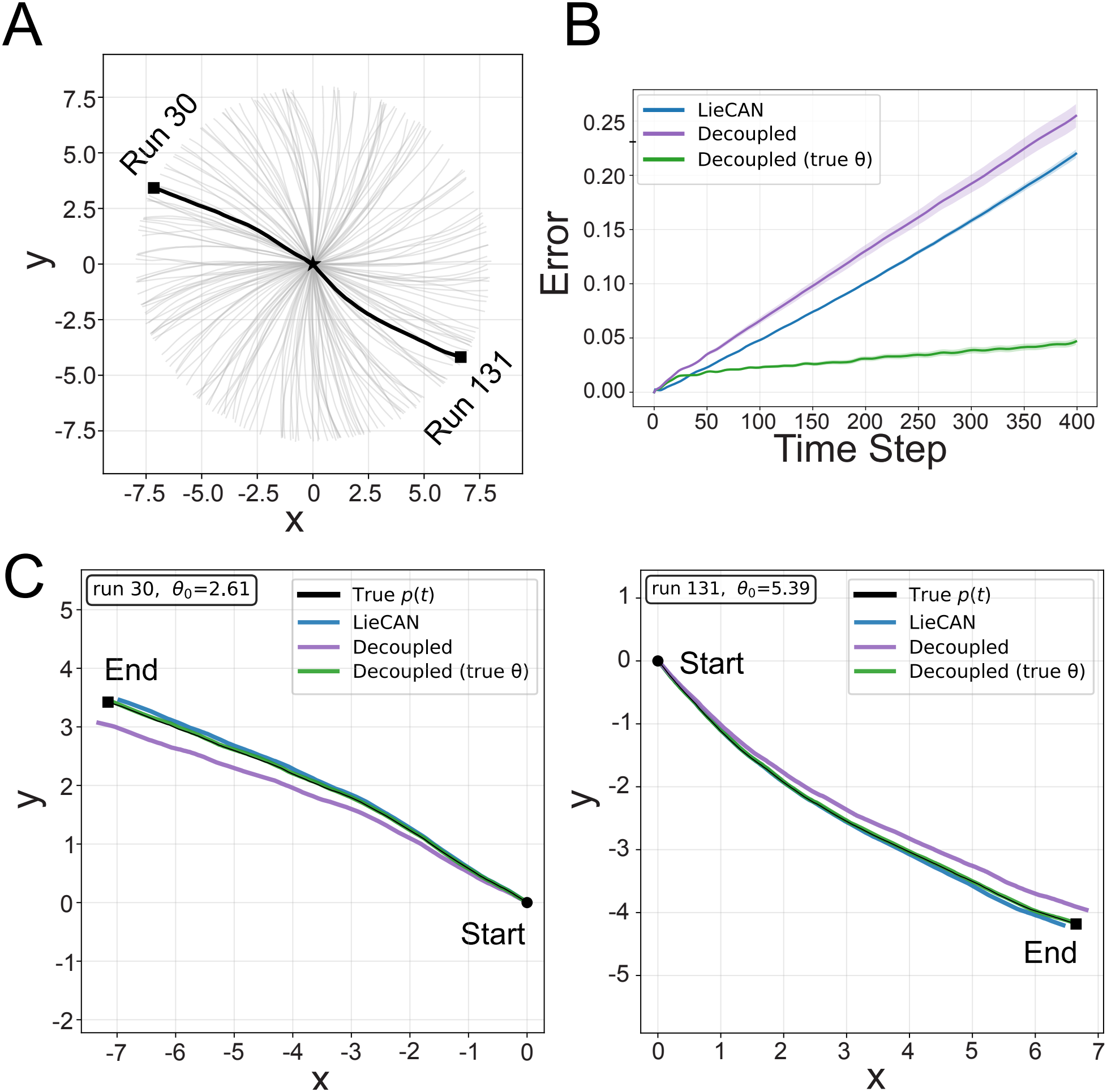
LieCAN path integrates body-frame velocity accurately. (A) True trajectories for all *n* = 200 runs, aligned to a shared start (star). Runs 30 and 131 (black) are shown in (C). (B) Positional error, the Euclidean distance between decoded and true position, over time (mean ± s.e.m., *n* = 200). Conditions are LieCAN, the decoupled network with heading from a ring attractor, and the decoupled network given the true heading. (C) True position *p*(*t*) and decoded positions for the three conditions on runs 30 (*θ*_0_ = 2.61) and 131 (*θ*_0_ = 5.39).

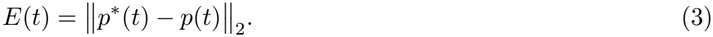

LieCAN decode tracked the true path closely (two representative trials, Fig. 4C). Errors grew roughly linearly over the trial for all three models (Fig. 4B). LieCAN finished at an error of 0.2199 ± 0.0039 (mean ± sem) while the ring-heading network finished higher, at 0.2548 ± 0.0109, with a larger spread across trials. The ideal true-heading network finished at 0.0468 ± 0.0032, lower both in mean and spread than the other two.

We then asked whether the gap between LieCAN and the other models changes over the trial. For each run and model, we computed the difference in errors

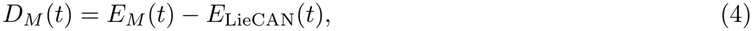

fitted a line to *D*_*M*_ (*t*) for both models, and tested the slopes with a one-tailed one-sample *t*-test (*n* = 200, *df* = 199). For the decoupled network the alternative was E[*b*] *>* 0. For the true-heading network it was E[*b*] *<* 0 (Table 1). The gap to the ring-heading network grew slowly in LieCAN’s favour (*p* = 3.1 × 10^−3^). The gap to the true-heading network grew in true-heading’s favour (*p* = 2.8 × 10^−88^). LieCAN therefore performs better than a decoupled network that must read its own heading, under our parameter choices. A decoupled network with exact heading is more accurate, but it relies on information the animal does not have.

**Table 1.** Slopes of per-run error-difference curves. *D*_*M*_ (*t*) = *E*_*M*_ (*t*) − *E*_LieCAN_(*t*) was fit by *a*_*M*_ + *b*_*M*_ *t*. One-tailed one-sample *t*-tests on *b*_*M*_, *n* = 200, *df* = 199.

| **Comparison** | **Mean slope** | **Sem** | *t***-statistic** | *p***-value** |
|---|---|---|---|---|
| Ring heading vs LieCAN | 8.15 × 10<sup>−5</sup> | 2.95 × 10<sup>−5</sup> | 2.766 | 3.11 × 10<sup>−3</sup> |
| True heading vs LieCAN | −4.67 × 10<sup>−4</sup> | 1.32 × 10<sup>−5</sup> | −35.474 | 2.77 × 10<sup>−88</sup> |

### A single PI gain recalibrates heading and position together

The path integration gain sets the ratio between a velocity input and the translation of the representation of pose on a path integrating network. Accurate path integration requires a gain value that is calibrated to the world, and recalibrated with changes in the body or velocity sensing [20]. Recently, Jayakumar et al. [21] report that when rats run on a circular track, path integration (PI) gain of head direction cells and hippocampal place cells recalibrate simultaneously. In LieCAN, there is a single PI gain *G* that scales the body velocity, so any change in *G* acts on heading and position together. We compared this with a decoupled CAN in which heading and position are separate attractors with their own gains, D and H, respectively. If these gains are synchronized by a separate mechanism, we asked whether it can capture the unified recalibration observed experimentally.

LieCAN applies a single gain *G* to the network (Fig. 5A), whereas the decoupled CAN applies *H* to the place attractor and *D* to the heading attractor (Fig. 5B). Under the decoupled CAN, the two gains drift under independent noise, but are pulled together with coupling strength *κ* at each time step (Methods, Eqs (33)–(34)). For a matched comparison, LieCAN receives the position gain, *G*_*t*_ = *H*_*t*_. Both models share the same trajectory on each trial. We used *κ* = 0.05 (Table 2).

**Fig 5.**
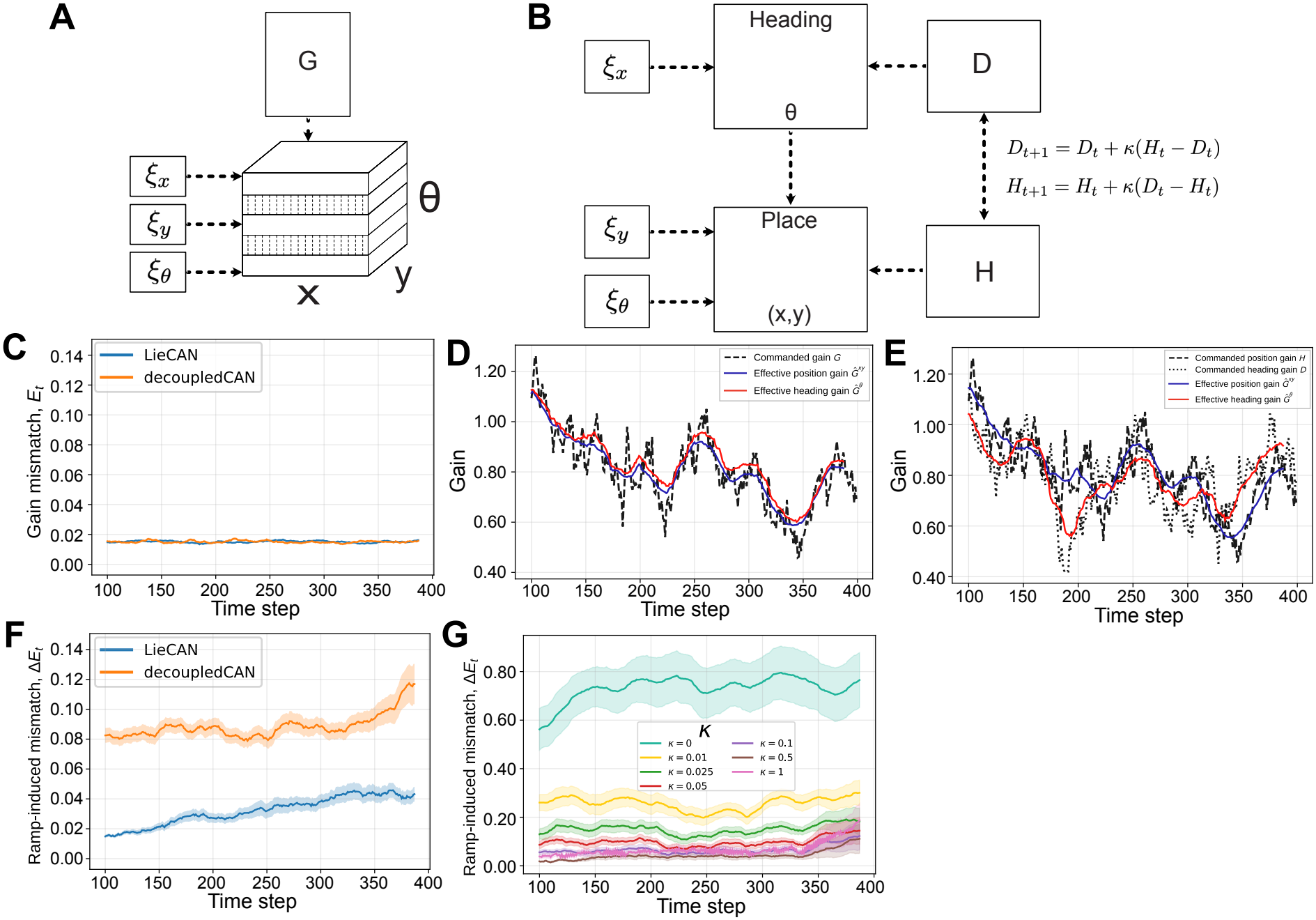
LieCAN keeps heading and position gain recalibration coupled. (A) LieCAN, with one PI gain *G* applied to all three body-frame velocity components. (B) Decoupled CAN, with separate heading and place attractors driven by gains *D* and *H*, coupled with strength *κ*. (C) Gain mismatch 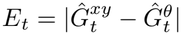 between the effective position and heading gains at a commanded gain of one, for both models. (D) Commanded gain *G* and effective gains *Ĝ*^*xy*^ and *Ĝ*^*θ*^ for LieCAN in an example trial under a noisy ramped gain. (E) Commanded gains *H* and *D* and effective gains *Ĝ*^*xy*^ and *Ĝ*^*θ*^ for the decoupled CAN in the same trial (*κ* = 0.05). (F) Ramp-induced gain mismatch 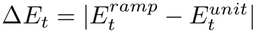 for both models (*κ* = 0.05 for the decoupled CAN). (G) Ramp-induced gain mismatch Δ*E*_*t*_ for the decoupled CAN at coupling strengths *κ* ∈ {0, 0.01, 0.025, 0.05, 0.1, 0.5, 1}. In C, F and G, lines show the mean and shading the SEM, over 200 trials in C and F and 30 trials per value of *κ* in G.

**Table 2.**
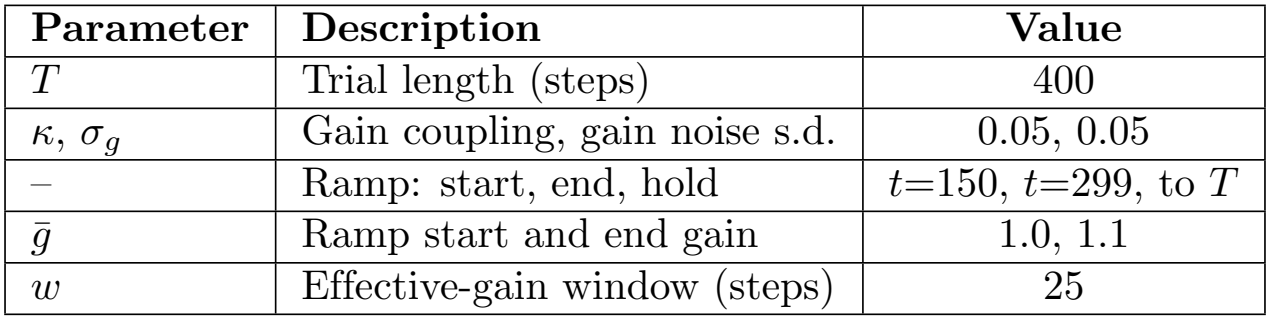
Parameters for the joint PI gain recalibration simulations. Other LieCAN parameters are as in Table A. Velocity gains and offsets are in Table C.

For each model we measured an effective position gain *Ĝ*^*xy*^ and an effective heading gain *Ĝ*^*θ*^. This measures how far the decoded position and heading actually moved, relative to how far they were commanded to move, over a short sliding window. A gain of one means the network integrates exactly as commanded (see Methods, Sec. “Joint PI gain recalibration simulations”, for details).

The gain mismatch *E*_*t*_ at unit gain was 0.01510 ± 0.00016 in LieCAN and 0.01510 ± 0.00022 in the decoupled CAN (mean ± SEM) and flat over time (Fig. 5C).

We then simulated a cue-conflict trial adapted from Jayakumar et al. [21], ramping the commanded gain from 1.0 to 1.1, with noise (see Methods, Sec. “Joint PI gain recalibration simulations“, for details). Fig. 5D and E show one representative trial, for LieCAN, and Decoupled CAN, respectively. In LieCAN, the effective position and heading gains tracked the commanded gain together (Fig. 5D). In the decoupled CAN, *H* and *D* drifted apart under independent noise, and the two effective gains separated with them (Fig. 5E).

Ideally, both models would show no mismatch at unit gain. The small baseline mismatch in Fig. 5C is an artefact of the simulation, arising from the finite estimation window and the network parameters, rather than a property of either architecture. To remove it, we subtracted each trial’s unit-gain mismatch from its mismatch under the ramp, on the same trajectory. The resulting quantity, 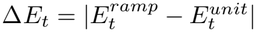, measures only the mismatch introduced by recalibration (Fig. 5F). This ramp-induced mismatch was 2.8 times larger in the decoupled CAN than in LieCAN (0.088 ± 0.003 versus 0.032 ± 0.003; larger in 95% of trials; Wilcoxon signed-rank *p <* 10^−30^).

We next asked how the coupling strength *κ* affects the ramp-induced gain mismatch in the decoupled CAN. We repeated the ramp simulation over a range of coupling strengths (30 trials per condition; Fig. 5G). Without coupling (*κ* = 0), Δ*E*_*t*_ rose to about 0.8. It fell steadily as *κ* increased, and rose again as *κ* approached 1. A decoupled design can therefore reproduce joint recalibration, but only if an additional mechanism ties its two gains together strongly at every time step. In LieCAN, the coupling follows from the single gain on a joint *SE*(2) state, with no extra mechanism.

### The LieCAN bump can represent pose uncertainty

The shape of an attractor bump, and not only its centre, may carry important information. We asked whether uncertainty could be encoded in an attractor network representing 2D place and head direction together. A robot driven straight ahead with noisy wheel speeds ends in a curved, banana-shaped distribution of positions. Long et al. [24] showed that this distribution is well described by a Gaussian on *SE*(2), and increasingly poorly by a Euclidean Gaussian as heading uncertainty grows.

Treating the bump as a posterior over pose, with its centre as the estimate and its shape as the uncertainty, we asked whether the LieCAN bump can take on this shape. By design, the LieCAN kernel *J*_*lie*_ is a Gaussian on *SE*(2) (Eq (8)). If the bump of a continuous attractor inherits the geometry of its connectivity kernel, then the shape of LieCAN’s bump should take the same shape as the LieCAN kernel. As a control, we ran the same network with *J*_*lie*_ replaced by a Euclidean Gaussian kernel *J*_*euclid*_ with the same covariance. A Euclidean Gaussian has an elliptical shape for any covariance, so the bump of this network should not curve.

To test whether LieCAN can reproduce a curved posterior, we needed a target covariance for *J*_*lie*_. We obtained it by fitting a Gaussian on *SE*(2) to the endpoints of noisy straight-line trajectories (Fig. 6A; Sec. “Lie-Gaussian fitting”). The fitted exponential-coordinate covariance is

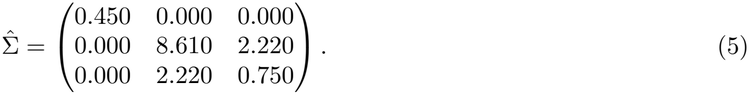

The off-diagonal entry 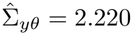 couples lateral displacement to heading. We used 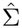 as the kernel covariance Σ_*J*_ for both the Lie-kernel and Euclidean-kernel networks. This lets us ask whether the LieCAN bump inherits the curved shape that this covariance produces on *SE*(2).

**Fig 6.**
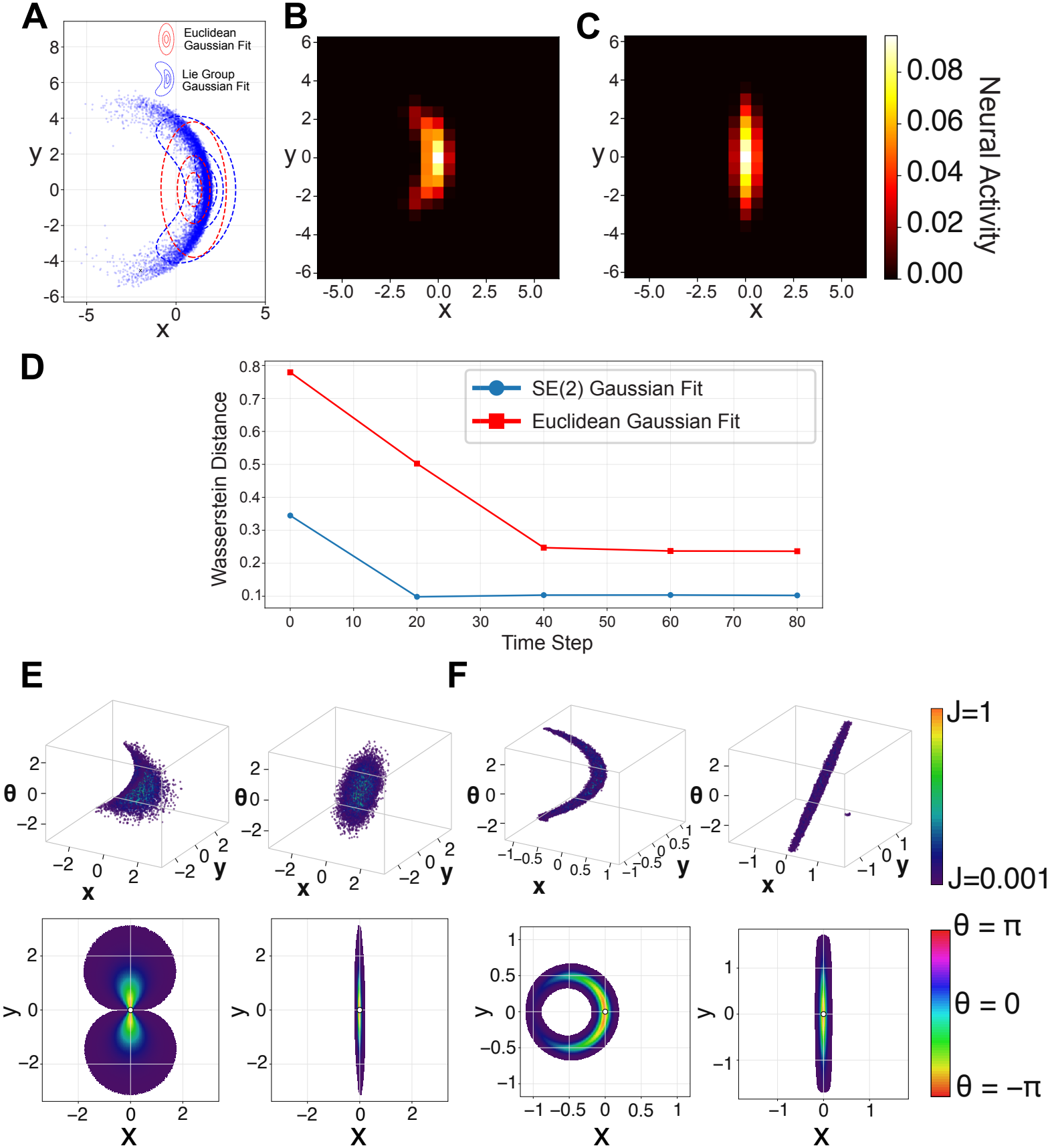
The LieCAN stationary bump can be curved and is best fit by a Gaussian on *SE*(2). (A) Endpoints of *M* = 10000 noisy straight-line *SE*(2) trajectories (blue points), with contours of a Euclidean-Gaussian fit (red) and a Gaussian on *SE*(2) fit (blue). (B) LieCAN stationary activity *P*_*SE*(2)_(*x, y*), marginalized over *θ*. (C) Stationary activity *P*_*euclid*_(*x, y*) of the same network with the Euclidean kernel *J*_*euclid*_, marginalized over *θ*. (D) Wasserstein-1 distance between the LieCAN activity and a Gaussian on *SE*(2) (blue) or a Euclidean Gaussian (red), each refitted at every sampled time step. **(E)** Kernel activity for a covariance fitted to a bowtie-shaped point cloud (Eq. (51)). The top row shows the activity in (*x, y, θ*): under *J*_lie_ it forms a bowtie (left), and under *J*_euclid_ a flat ellipse (right). The bottom row shows the corresponding (*x, y*) marginals. **(F)** Same as E for a covariance fitted to a helix-shaped point cloud (Eq. (50)). Under *J*_lie_, the activity forms a helix in (*x, y, θ*), whose (*x, y*) marginal is a circular arc (left). Under *J*_euclid_, it forms a straight line (right). In E and F, colour is kernel activity *J*.

#### The LieCAN bump can curve

Figs. 6B,C show the stationary activity of each network for a representative trial, marginalized over *θ*. The LieCAN marginal *P*_*SE*(2)_(*x, y*) bends in the plane, giving a banana-shaped distribution. The Euclidean-kernel marginal *P*_*euclid*_(*x, y*) is an ellipse. The two networks share the same covariance and differ only in the kernel, so the difference comes from the kernel geometry. The group logarithm in *J*_*lie*_ lets lateral displacement and heading combine to bend the bump in the plane, whereas coordinate subtraction in *J*_*euclid*_ cannot.

#### The curved bump is fit better by a Gaussian in *SE*(2) than Euclidean space

Fig. 6B and C show the difference in shape by eye. To quantify it, we asked which family of Gaussians describes each bump. From the stationary activity of each network, we estimated a mean and covariance in two ways: as a Gaussian on *SE*(2) and Euclidean space. We then evaluated each fitted Gaussian on the network grid and compared it with the activity it was fitted to (Sec. “Lie-Gaussian fitting”). If a bump has the shape of one family, the Gaussian of that family with the same mean and covariance should reproduce it, and the other family should not.

*P*_*SE*(2)_ and *P*_*euclid*_ denotes the normalized activity of LieCAN and of the Euclidean-kernel network, and 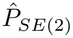 and 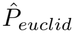 the fitted Gaussians. 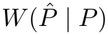 is the Wasserstein-1 distance between the activity and its fit. Smaller values mean a better fit.

For the LieCAN bump, the Gaussian on *SE*(2) is the closer fit, 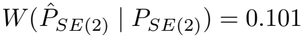 against 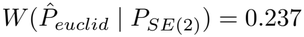. For the Euclidean-kernel bump, the Euclidean Gaussian is the closer fit, 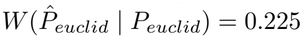 against 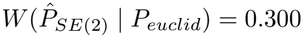. Fig. 6D shows that the gap for LieCAN opens as the bump converges.

#### The Lie kernel supports other non-elliptical shapes

We used the curved ‘banana’ shape in our experiments because it is the distribution of end positions for a robot driving straight ahead with noisy wheel speeds [24], and thus has direct consequences for modelling uncertainty, but it is only one of the non-elliptical shapes a Gaussian on *SE*(2) can take. To illustrate the generality of LieCAN, we fitted two other covariances Σ_*J*_ to point clouds with a chosen geometry and plotted the kernel activity they produce (Fig. 6E and F; Sec. “Lie-Gaussian fitting”). Under *J*_*lie*_, the first covariance gives a bowtie (Fig. 6E, left) and the second gives a helix (Fig. 6F, left). Under *J*_*euclid*_ with the same covariances, these activities are ellipsoidal (Fig. 6E,F, right).

## Discussion

We introduced LieCAN, a continuous attractor network defined on the non-commutative Lie group SE(2). The egocentric-to-allocentric transformation is embedded in its recurrent connectivity through a right multiplication on SE(2). Our main findings are as follows.

1. The network converges from random initial conditions to a single localized bump. The converged location depends on the initial condition, indicating the network having a continuous family of stationary states along SE(2).
2. The network path integrates body-frame velocity, with no heading signal supplied by an external attractor.
3. In simulation, a single path integration gain applied to the joint state recalibrates position and heading together. A decoupled CAN with separate position and heading attractors diverges under the same noisy conditions. This reproduces the coupling reported by [21].
4. The stationary LieCAN bump reproduces the banana-shaped distribution of pose uncertainty under heading noise. A similar network that uses a Euclidean kernel does not. We further propose that LieCAN could be used in RatSLAM-type models [29].

### Path integration without explicit routing from a heading network

Existing planar CAN models route heading into the position update at every time step. In the model of [16], a head direction network selects which layer of the integrator population is active. In the models of [14] and [13], each neuron carries a fixed preferred direction and its velocity drive is gated by an externally supplied heading. In both cases the offset direction is correct only while the heading signal is present and accurate. Other models take an allocentric velocity as given and do not address the transformation [17, 18].

LieCAN instead uses heading as a coordinate of the attractor manifold. The right group action rotates the offset of each neuron by that neuron’s own heading, so the recurrent connectivity performs the transformation. The network takes body-frame velocity directly and no rotation is computed at any step.

Making heading a state variable has a second consequence. Heading inherits the stability of the attractor.

In the routing architecture, heading is a feedforward input, and a transient loss of that input leaves the integrator without a direction. In LieCAN, the same recurrent dynamics that hold position also hold heading, so the network keeps a direction estimate when input is absent.

### Assumptions of the model

Cells tuned to the full pose (*x, y, θ*) exist [7, 8], but it remains unclear whether attractor dynamics maintain this joint representation. Prior work has shown one benefit of an attractor on the joint pose: it can hold competing pose hypotheses in ambiguous environments [27]. Our results suggest three further potential benefits: the recurrent connectivity can carry the egocentric-to-allocentric transformation, a single gain can keep position and heading calibrated together, and the kernel can represent curved pose uncertainty.

Conjunctive grid-by-direction cells have long been proposed as the stage of MEC that carries direction-specific input for path integration [8, 11], and recent recordings have linked them further to path integration [30]. Vollan et al. [30] also report putative connections among conjunctive grid-by-direction cells. Putative connections are not yet evidence of recurrent connectivity with the structure LieCAN requires, in which each cell’s connections are offset along its own preferred heading. Whether such connectivity exists among conjunctive grid cells or place-by-direction cells [7] is an open question.

### Consequences for robotics algorithms

The results in Sec. “The LieCAN bump can represent pose uncertainty” suggest that LieCAN’s connectivity kernel does more than support path integration. Because it is a Gaussian on *SE*(2), it can also represent pose uncertainty in a way a Euclidean CAN, such as the RatSLAM pose-cell network [29], cannot. The position-heading coupling in the “banana” distribution [24] is encoded in the off-diagonal kernel covariance, and we have shown this “banana” shape carries over to the stationary bump.

A natural extension is to test this in a robotics setting, similar to the SLAM experiments of Milford et al. [27, 29], by embedding LieCAN as the pose-estimation module of a SLAM pipeline and comparing it to a RatSLAM-style network under heading noise, to see whether representing this coupling improves localization under uncertainty.

One conceptual issue is that a fixed connectivity kernel may not be able to track a time-varying uncertainty via any local Hebbian or synaptic learning rule in the brain, since such rules likely act on a slower timescale than uncertainty changes. In a robotics implementation this constraint doesn’t apply, since the kernel is just a matrix that can be updated directly rather than learned. This suggests a closed-loop scheme in which the kernel covariance 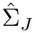 is updated on-line from estimated motion-noise statistics, growing during periods with no corrective input and reset by a landmark or loop-closure mechanism whenever the agent recognizes a familiar location. This would keep the uncertainty from growing unboundedly, expanding only during confusing or landmark-free stretches of navigation and collapsing once a correcting signal is available, giving LieCAN a practical way of representing pose uncertainty in a robotics context, even if such an update rule may be biologically implausible.

### Computational cost

The all-to-all recurrent connectivity of LieCAN scales as *O*(*N* ^2^) in the number of neurons, and for a three-dimensional pose lattice this becomes prohibitively large on standard hardware (Sec. “Computational implementation”). Three points mitigate this concern for the biological plausibility of the model. First, the brain likely maintains a coarser or sparser representation than the uniform all-to-all lattice modelled here; sparse connectivity would reduce the effective cost substantially, and the model does not rule this out. For example, [27] implemented the RatSLAM pose-cell network using a *k*-nearest-neighbours connection scheme rather than all-to-all weights, and achieved accurate path integration, suggesting that sparse connectivity is sufficient in practice. Second, the *O*(*N* ^2^) cost of convolution is a bottleneck of serial computation on standard computer architectures, not of the underlying neural computation itself. The brain performs massively parallel analog computation across neurons simultaneously, so the sequential cost that limits our simulation does not translate directly into a biological constraint. Third, neurons in the brain participate in many processing streams simultaneously; the neurons supporting a pose attractor are not exclusively reserved for it, so the raw neuron count implied by the model does not correspond to a dedicated pool removed from other functions. For these reasons, while the network is expensive to simulate on a computer, there is no strong reason to conclude it is implausible as a biological circuit. See Sec. S4 Appendix. Hyperparameter selection and computational implementation for a discussion of how we implemented the computations on hardware.

## Materials and methods

### LieCAN model

Consider a population of neurons arranged uniformly on a Lie group *G*, where *G* = *SE*(2) for the planar pose representation. Each neuron is assigned a unique coordinate *g* ∈ *G*, and the synaptic activity of the neuron at pose *g* at time *t* is denoted *s*(*g, t*) ≥ 0. We work in the continuum neural-field limit [12, 28, 31].

Adapting the MADE framework [28] to a Lie group, the network dynamics are

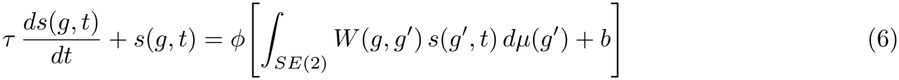

where *τ* is the neural time constant, *b >* 0 is a constant excitatory drive, *ϕ* is a ReLU nonlinearity, *W* (*g, g*^′^) is the recurrent connectivity kernel, and *dµ*(*g*^′^) is the bi-invariant Haar measure on *SE*(2) [32]. The connectivity kernel takes the inhibition-dominated form

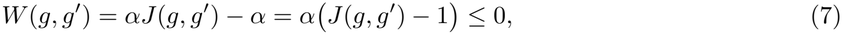

with *α >* 0 and *J*(*g, g*^′^) ≥ 0.

Eq. (6) as written supports a stationary bump but provides no mechanism for integrating velocity input. The path-integrating QAN construction (Sec. “QAN construction on *SE*(2)”) replaces the single network with 2*d* = 6 coupled sub-networks, each with its own asymmetric offset, and adds a velocity-modulated drive. We return to this once the kernel choice is established.

#### Connectivity kernel

The kernel *J*_*lie*_(*g, g*^′^) in Eq. (7) is taken throughout as a Gaussian on *SE*(2),

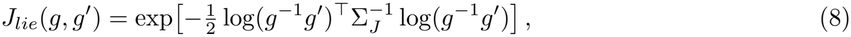

where *g, g*^′^ ∈ *SE*(2). This is the natural Lie-group analogue of the Euclidean Gaussian, with the Mahalanobis distance defined in exponential coordinates. This kernel is symmetric, *J*_*lie*_(*g, g*^′^) = *J*_*lie*_(*g*^′^, *g*), and left-invariant, *J*_*lie*_(*hg, hg*^′^) = *J*_*lie*_(*g, g*^′^) (S3 Appendix), which is the Lie-group analogue of translational invariance of a Euclidean kernel.

The MADE construction [28] supplies a kernel offset by *δE*_*m*_ along the *m*-th Lie-algebra direction. We implement this as a group action by the exponential map in the direction *E*_*m*_.

#### Path integration offset via a right group action

The body-frame offset applies the group exponential map and right-multiplies onto *g*^′^:

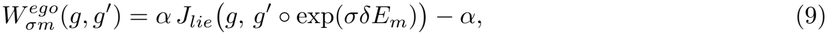

where *σ* ∈ {+, −}, *m* ∈ {*x, y, θ*}, and *E*_*m*_ ∈ 𝔰𝔢(2) is the Lie-algebra generator of motion along *m*. Because right-multiplication by exp(*δE*_*m*_) acts in the body frame of the neuron at *g*^′^, the offset *rotates with g*^′^’s own heading. Explicitly, with *g* = (*x, y, θ*), the three generators produce:

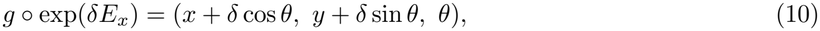

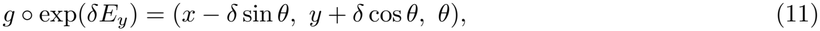

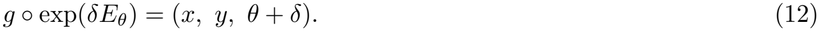

The *E*_*x*_ offset is forward in the body’s heading direction, the *E*_*y*_ offset is sideways in the body’s heading direction, and the *E*_*θ*_ offset is a pure rotation. Notice though that the offset in allocentric coordinates is modulated by cosine and sine factors (Eqs. 10-12), implementing the egocentric-allocentric transformation directly into the recurrent connectivity (Fig 2 and S2 Appendix), with no per-time-step coordinate transformation required.

#### QAN construction on *SE*(2)

We now construct the full path-integrating network as a (Quasi-periodic attractor network) QAN on *SE*(2) [28]. Because *SE*(2) is a Lie group, it is parallelizable [33]. Thus we can use the three left-invariant vector fields generated by the Lie-algebra basis {*E*_*x*_, *E*_*y*_, *E*_*θ*_} to form a global frame of nowhere-vanishing vector fields on *SE*(2), allowing us to path integrate. The QAN construction therefore uses 2*d* = 6 coupled sub-networks, indexed by direction *m* ∈ {*x, y, θ*} and sign *σ* ∈ {+, −}.

The continuous-time dynamics of the (*σ, m*)-th sub-network, using the egocentric offset kernel 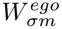 (Eq. (9)) and the raw egocentric velocity input *ξ*_*σm*_(*t*), are

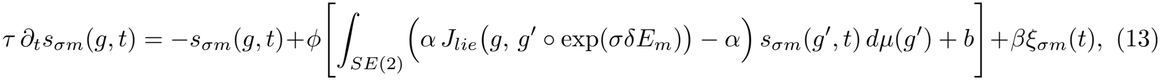

with *ϕ* a ReLU, *b >* 0 a constant bias, and *β >* 0 a velocity gain.

#### Velocity drive to each channel

Writing the egocentric velocity as the twist

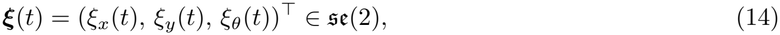

and defining the signed selectors *δ*_±*m*_ = ±*e*_*m*_ where {*e*_*x*_, *e*_*y*_, *e*_*θ*_} is the standard basis of 𝔰𝔢(2), the drive to channel (*σ, m*) is the projection of the twist onto the corresponding Lie-algebra direction:

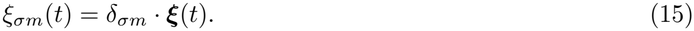

For example, the drive to the (+, *x*) channel is simply *ξ*_*x*_(*t*). Each channel integrates motion along one fixed Lie-algebra direction.

#### Net network activity

The net network activity is the average across the six sub-networks,

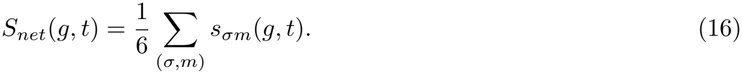

When the velocity drive vanishes, *ξ*_*σm*_(*t*) = 0, the six asymmetric kernels balance pairwise (Sec. “Effective symmetry of the combined kernels for LieCAN”) and the network admits a stationary bump (Sec. “Stability of LieCAN”). When *ξ*_*σm*_(*t*) ≠ 0, the resulting imbalance produces a preferential drive along the corresponding Lie-algebra direction, moving the bump along the manifold and showing a capability to path integrate.

#### Decoding the bump center

We decode the bump center 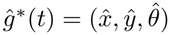 from the net activity. Position is the activity-weighted mean,

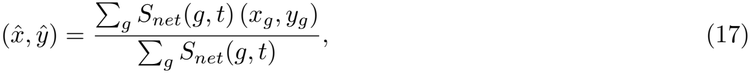

and heading is the activity-weighted circular mean,

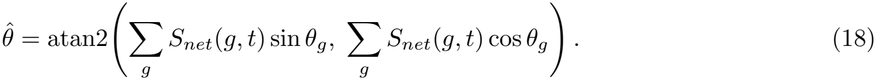

These define the decoded trajectory.

### Decoupled CAN

The main comparison model represents position and heading in two separate networks: a planar attractor on ℝ^2^ and a ring attractor on *S*^1^, each built with MADE [28]. Here, there is no network on *SE*(2) at all. Heading is carried by its own network, and the plane never sees *θ* except through its velocity input.

#### Plane and ring networks

Both are QANs with Euclidean Gaussian kernels,

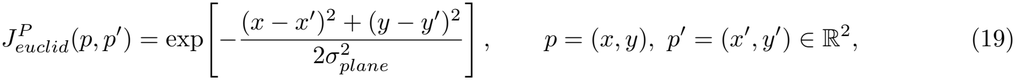

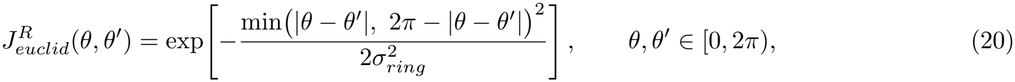

The plane has four sub-networks, (*σ, m*) with *m* ∈ {*x, y*}, and the ring has two, *σ* ∈ {+, −}. Each sub-network evolves as

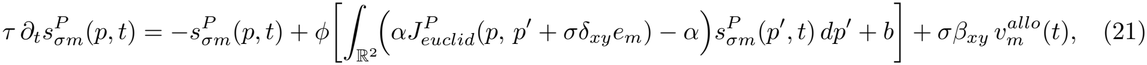

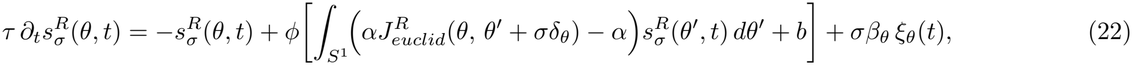

where *e*_*m*_ is the unit vector along *m*, and the ring offset wraps modulo 2*π*. Like LieCAN, the net network activity is the average across all sub-networks. The plane has aperiodic boundaries over the same (*x, y*) domain as LieCAN, and the ring is periodic. Kernel widths are matched to LieCAN’s diagonal covariance (*σ*_*plane*_ = 2, *σ*_*ring*_ = 1; S4 Appendix), and *α, b* and *τ* are shared.

#### Heading-dependent velocity routing

The plane cannot use the egocentric translational velocity, so at each step it is rotated into the world frame by the heading decoded from the ring,

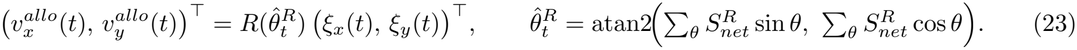

Within a time step the ring is updated first, and its new heading rotates the input to the plane.

#### Decoding

Position is the activity-weighted centre of mass of 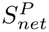 and heading is 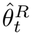, giving the decoded pose 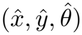. Velocity gains and offsets were calibrated separately for the plane and the ring (S4 Appendix).

### Creating a trajectory on *SE*(2)

All path-integration experiments use discrete-time agent trajectories generated on *SE*(2) by right-multiplication with the exponential map. Let *g*_*n*−1_ ∈ *SE*(2) denote the pose at time step *n* − 1, with coordinates

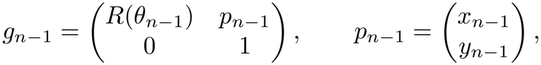

and let the body-frame twist at step *n* − 1 be ***ξ***_*n*−1_ = (*ξ*_*x,n*−1_, *ξ*_*y,n*−1_, *ξ*_*θ,n*−1_)^⊤^, with linear velocities expressed in the body frame and angular velocity *ξ*_*θ,n*−1_. The discrete-time kinematic update is

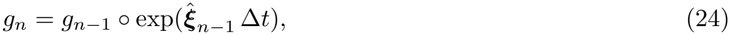

where the hat map gives

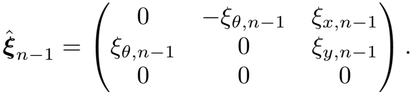

### Stability of the bump experiments

#### Initialization

We drew *M* = 250 seed poses independently and uniformly from *x* ∈ [−2, 2], *y* ∈ [−2, 2] and *θ* ∈ (−*π, π*). At each pose we placed a point bump: every neuron whose manifold distance from the seed was at most 0.1 times the maximum distance was set to activity 1, and the rest to 0, following MADE [28]. LieCAN used velocity gains *β*_*x*_ = *β*_*y*_ = 11.817 and *β*_*θ*_ = 10.417, and offsets *δ*_*x*_ = *δ*_*y*_ = 0.330 and *δ*_*θ*_ = 0.346. The remaining network parameters are those in Table A.

#### Protocol

Each trial had three phases. In the first, LieCAN ran with zero velocity input for at most *T* = 400 steps (Δ*t* = 1) and was allowed to settle. In the second, we applied a constant body-frame twist ***ξ*** = (0.01, 0, 0) for 50 steps. This commands a translation of length 0.5 along the heading of the bump. In the third, the input was removed and the network settled again under the same criterion, for at most 400 steps. No noise was added to the zero input or to the forward velocity input.

#### Convergence

At each step we recorded the change in net activity,

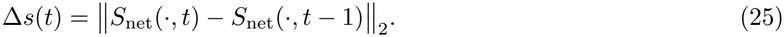

A phase was declared converged at the start of the first run of *n* = 10 consecutive steps with Δ*s*(*t*) *< ϵ*_conv_ = 5 × 10^−3^. That step is *T*_conv_. If no such run occurred within 400 steps, the phase was scored as not converged.

### Measurements

The bump centre *g*^∗^ = (*x*^∗^, *y*^∗^, *θ*^∗^) was decoded from *S*_net_ at each settled state. The width about that centre in (*x, y, θ*) is the activity-weighted root-mean-square radius

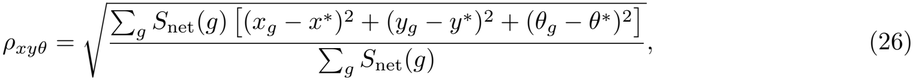

with heading differences wrapped to (−*π, π*]. We report *ρ*_*xyθ*_ at the two settled states, their difference, and their ratio. Drift during the first settling phase is the planar distance between the decoded centre and the seed pose, and the change in decoded heading. For the sustained velocity input, the decoded travel distance is the planar distance between the settled centres before and after the drive,

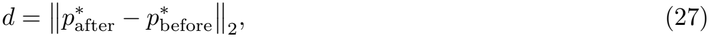

compared with the commanded length 0.5. The signed direction error is the angle from the commanded world direction (cos *θ*^∗^, sin *θ*^∗^), using the heading decoded before the velocity input, to the decoded displacement 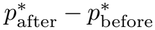. The change in decoded heading across the velocity input phase is 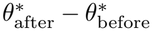.

### Path integration experiments

#### Trajectories

We generated *n* = 200 shared trajectories by the discrete update (Sec. “Creating a trajectory on *SE*(2)”)

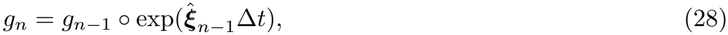

for *T* = 400 steps with Δ*t* = 1. The commanded body-frame twist was

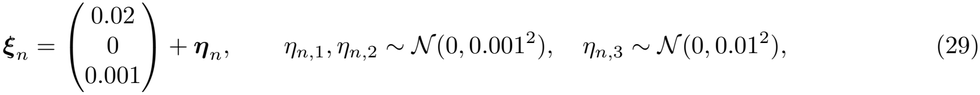

with the three noise components independent. The nominal motion is a slow forward translation with a small constant yaw, so the paths curve slightly. The initial pose was *g*_0_ = (0, 0, *θ*_0_) with *θ*_0_ ∼ Uniform(0, 2*π*) drawn independently per run. The noise-free path length is 0.02 × 400 = 8.

#### Protocol

Each trial began from a bump settled at rest, as in Sec. “Stability of LieCAN”. The network was then driven for *T* = 400 steps along that run’s trajectory. All models on a given run received the same body twist.

#### Models

LieCAN’s velocity gains and offsets are those of Sec. “Stability of the bump experiments”. The decoupled gains and offsets were

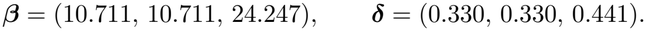

#### Error metric

At each step we decoded the bump centre and recorded the planar position, using

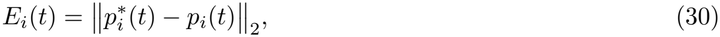

so *E*_*i*_(0) = 0 and later error is the drift of the decode away from the true path.

#### Statistical comparison

For each run *i* and each decoupled condition *M* ∈ {ring heading, true heading} we formed

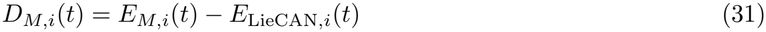

and fitted *D*_*M,i*_(*t*) = *a*_*M,i*_ + *b*_*M,i*_*t*. The slopes were tested with a one-tailed one-sample *t*-test against zero (*n* = 200, *df* = 199). For ring heading the alternative was E[*b*] *>* 0 (the gap grows in LieCAN’s favour). For true heading it was E[*b*] *<* 0 (the gap grows in that network’s favour).

### Joint PI gain recalibration simulations

We compared LieCAN, in which one gain *G*_*t*_ scales the full body-frame twist, with a decoupled CAN in which a planar and a ring attractor are driven by separate gains *H*_*t*_ and *D*_*t*_. Each trial used the same trajectory for both models and for both gain conditions.

#### Trajectories

Trajectories were generated on *SE*(2) as in Sec. “Creating a trajectory on *SE*(2)” (Eq (24)), with *T* = 400 steps, Δ*t* = 1 and body-frame twist

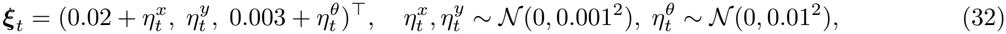

starting from *g*_0_ = (0, 0, *θ*_0_) with *θ*_0_ ∼ Uniform(0, 2*π*).

#### Models

LieCAN followed Eq (13) on a lattice with spacing Δ_*xy*_ = 0.5, Δ_*θ*_ = 0.25 over (*x, y*) ∈ [−4*π*, 4*π*]^2^, *θ* ∈ [−*π, π*), with velocity drive *G*_*t*_ ***ξ***_*t*_. The decoupled CAN combined a planar QAN on ℝ^2^ (four sub-networks, same domain and spacing) and a ring QAN on *S*^1^ (two sub-networks, Δ_*θ*_ = 0.25), built with MADE [28]. Kernel widths, *α* and *τ* matched LieCAN (Table A). At each step the ring received *D*_*t*_ *ξ*_*θ,t*_. The heading 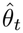 decoded from the ring (activity-weighted circular mean) then rotated the translational input to the plane, 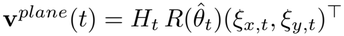. Velocity gains *β* and offsets *δ* of both models were selected as described in Sec. “Velocity gain *β* and offset magnitude *δ*” (Table C). Each network was initialized and settled with zero input as in Sec. “Stability of the bump experiments”.

#### Gain conditions

In the *unit gain* condition, *G*_*t*_ = *H*_*t*_ = *D*_*t*_ = 1. In the *ramp* condition, adapted from the cue-conflict manipulation of [21], a deterministic gain 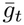 was held at 1 until *t* = 150, increased linearly to 1.1 at *t* = 299, and held at 1.1 thereafter. The gains followed

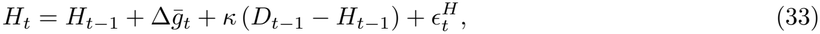

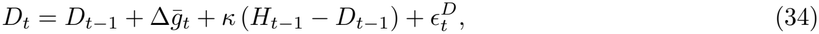

with 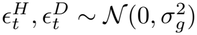 independent, *H*_0_ = *D*_0_ = 1, *κ* = 0.05, *σ*_*g*_ = 0.05, and gains bounded below at zero. LieCAN received the position gain, *G*_*t*_ = *H*_*t*_.

#### Effective gains

Effective gains were computed over a centred window *W*_*t*_ of *w* = 25 steps as decoded motion divided by commanded motion:

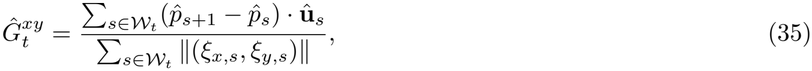

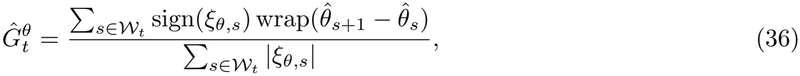

where **û**_*s*_ is the unit commanded translation rotated into the world frame by the decoded heading, and wrap(·) maps to (−*π, π*]. Signing each turn by its commanded direction keeps the denominator from cancelling when left and right turns alternate. Coupling was quantified by 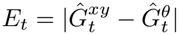, and the effect of the ramp by 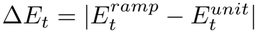 on the same trajectory.

#### Analysis

We ran 200 trials (seeds 42–241), each with its own trajectory and gain noise. For each trial, *E*_*t*_ and Δ*E*_*t*_ were averaged over *t* ≥ 100. Results are reported as mean ± SEM of these trial averages across trials. The ratio between models is the ratio of these means. Models were compared using the per-trial averages of Δ*E*_*t*_, both as the fraction of trials in which the decoupled CAN was larger and with a paired Wilcoxon signed-rank test.

#### Coupling sweep

To test the effect of *κ*, we repeated the ramp condition for *κ* ∈ {0, 0.01, 0.025, 0.05, 0.1, 0.5, 1}, with 30 trials per value. All other settings matched the main ramp condition. At *κ* = 1, Eqs (33)–(34) swap *H* and *D* at each step rather than averaging them.

### Lie-Gaussian fitting

#### Kernel covariance from noisy trajectories

To set the kernel covariance to one that produces a banana shape, we simulated noisy straight-line motion and fitted a Gaussian on *SE*(2) to the endpoints. We integrated a body-frame twist for *T* = 300 steps with Δ*t* = 1, starting from *g*_0_ = (*x, y, θ*) = (−4, 0, 0). At each step the commanded twist is

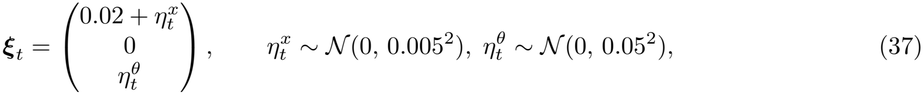

with noise drawn independently at every step and no lateral body velocity. The noise-free reference motion is straight-ahead dead reckoning with *ξ*_*x*_ = 0.02, *ξ*_*y*_ = 0 and *ξ*_*θ*_ = 0. Poses are updated by Eq (24). We ran *M* = 10000 independent trajectories, recorded each final pose, and fitted a Gaussian on *SE*(2) to the endpoints (Eqs (42) and (43)). The fitted covariance 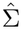 (Eq (5)) was used as the kernel covariance Σ_*J*_ of both networks below.

#### Network setup

We built LieCAN as Eq (13). The Euclidean-kernel control was the same model, but with *J*_*lie*_ replaced by the Euclidean Gaussian

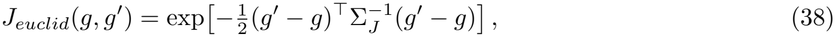

where *g*^′^ − *g* is the coordinate difference in (*x, y, θ*) with the *θ* difference wrapped to (−*π, π*]. The two networks therefore differed only in the kernel. Both kernels used the covariance 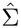 of Eq (5). The parameters *τ, α* and *b* were as in Table A, and the LieCAN offsets *δ* were as in Table C. Neurons tiled *x, y* ∈ [−2*π*, 2*π*] with spacing Δ_*xy*_ = 0.6 and *θ* ∈ [−*π, π*) with spacing Δ_*θ*_ = 2*π/*11 ≈ 0.571, giving a 21 × 21 × 11 grid. Each network was initialized with a point bump at *g*_0_ = (0, 0, 0) and run for 100 steps with zero velocity input, which is sufficient for convergence (Fig. 6D). The final activity *S*_*net*_(*g*) was normalized to unit mass on the grid,

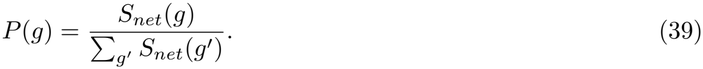

For Fig. 6B and C, we summed *P* over *θ* to obtain the marginals *P*_*SE*(2)_(*x, y*) and *P*_*euclid*_(*x, y*).

#### Parameter estimation

For the Euclidean-kernel activity *P*_*euclid*_(*g*), evaluated on grid points 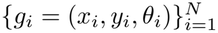 with normalized weights 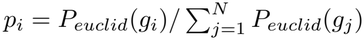, we estimate the Euclidean mean and covariance as

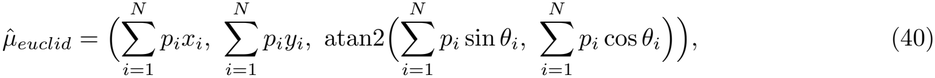

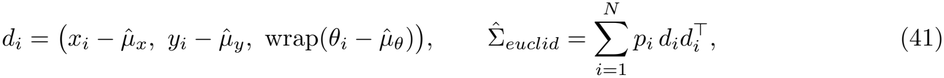

where wrap(*ϕ*) = atan2(sin *ϕ*, cos *ϕ*) ∈ (−*π, π*] wraps *θ* differences.

For LieCAN, evaluated on grid points 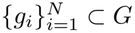 with the same weights *p*_*i*_, we estimate the group mean *µ* via the recursive update

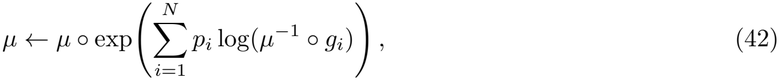

iterated until convergence, i.e. until 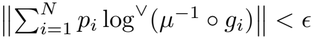 for a chosen tolerance (*ϵ* = 10^−8^). Given the converged mean, the covariance is estimated as

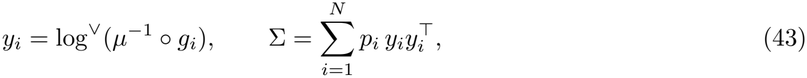

where for *SE*(2) each *y*_*i*_ = (*ξ*_*x*_, *ξ*_*y*_, *ξ*_*θ*_)_*i*_ ∈ ℝ^3^ is the exponential-coordinate representation of *g*_*i*_ relative to *µ*.

#### Parametric reconstruction

From each estimated mean and covariance we built a Gaussian of the same family on the network grid. The Gaussian on *SE*(2) has the form of *J*_*lie*_ (Eq (8)),

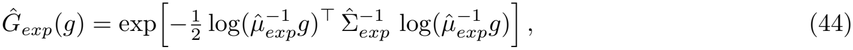

and the Euclidean Gaussian has the form of *J*_*euclid*_ (Eq (38)),

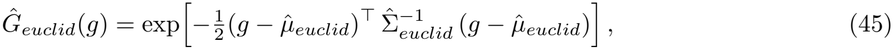

with the *θ* difference wrapped to (−*π, π*]. Each was normalized to unit mass on the grid,

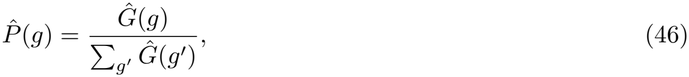

giving 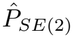 and 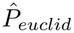.

#### Wasserstein distance

We quantified goodness of fit with the Wasserstein-1 distance [34], computed on the (*x, y*) marginal, using Euclidean cost in (*x, y*) and periodic wrapping in *θ*. For each network we computed a distance between its own parametric fit and its own activity, and a cross distance, between the other family’s fit and the same activity:

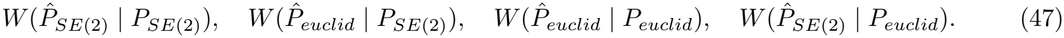

For Fig. 6D, we repeated this for the LieCAN activity every 20 steps. At each sampled step *t* we normalized *S*_*SE*(2)_(*t*), refitted both families to it, and computed 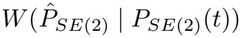 and 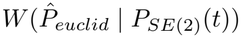.

#### Lie kernel beyond “banana”

To illustrate other kernel shapes (Fig. 6E and F), we used the same procedure as for the banana. We built a point cloud with the target geometry, fitted a Gaussian on *SE*(2) to it, and evaluated the resulting kernels on a grid. We used two target geometries, a helix and a bowtie.

##### Point clouds

Each cloud started as a straight line in exponential coordinates ***ξ*** = (*ξ*_*x*_, *ξ*_*y*_, *ξ*_*θ*_), with no forward component (*ξ*_*x*_ = 0). For a unit direction *u*, we drew

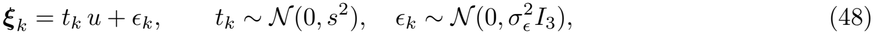

where *t*_*k*_ sets the position along the line and *ϵ*_*k*_ is a small isotropic jitter, drawn independently in each coordinate, that keeps the fitted covariance full rank. We discarded samples with |*ξ*_*θ,k*_| ≥ *π* and mapped each remaining sample to the group, 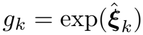. Under the exponential map, a straight line with nonzero *ξ*_*θ*_ becomes a curve in (*x, y, θ*). For a direction (0, *a, b*),

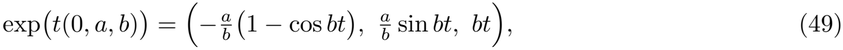

so the pose moves along a circle of radius |*a/b*| centred at (−*a/b*, 0) while the heading *θ* = *bt* changes in proportion to the distance travelled.

#### Helix

We used one line, *u* ∝ (0, 0.5, 1), with *N* = 5000, *s* = 1.5 and *σ*_*ϵ*_ = 0.05, which left 4914 poses. Because *ξ*_*θ*_ is nonzero along this line, the exponential map bends it into a circle of radius 0.5 centred at (−0.5, 0) in (*x, y*), while *θ* increases linearly along the curve. The cloud is therefore a helix in (*x, y, θ*).

#### Bowtie

We used two lines that turn in opposite directions. Half the draws used *u*_+_ ∝ (0, 1, +1), along which the heading turns left (counterclockwise) as the pose moves in +*y*. The other half used *u*_−_ ∝ (0, 1, −1), along which the heading turns right (clockwise). We used *N* = 5000, *s* = 1.2 and *σ*_*ϵ*_ = 0.05, which left 4998 poses. Under the exponential map, the two lines become mirror-image arcs of radius 1, centred at (−1, 0) and (1, 0) and touching at the identity. Together, the two arcs curve away from the identity in both directions, which gives the bowtie.

#### Covariance fitting

We fitted a Gaussian on *SE*(2) to each cloud as for the banana (Eqs (42) and (43)), giving every pose the same weight, *p*_*k*_ = 1*/N*. The mean was initialized at the identity, and the iteration was stopped after 20 updates or once the update norm fell below 10^−8^. In both cases the fitted mean was within 0.02 of the identity. The fitted covariances were

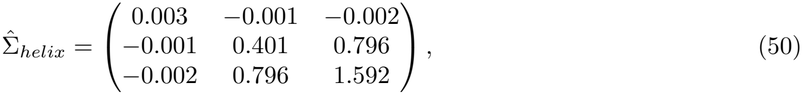

and

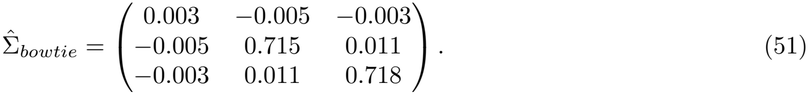

In 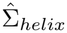, almost all of the variance lies along the single direction *u*, so lateral velocity and rotation are strongly coupled. In 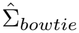, the opposite couplings of the two lines cancel, leaving 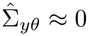 with comparable lateral and heading variance and almost no forward variance.

##### Kernel evaluation and plotting

For each fitted covariance Σ_*J*_, we evaluated *J*_*lie*_(*e, g*) and *J*_*euclid*_(*e, g*) relative to the identity *e* (Eqs (8) and (38)) on a regular 61 × 61 × 36 grid over (*x, y, θ*), and plotted the grid poses with *J* ≥ 10^−3^.

## Acknowledgements

We would like to thank Lior Silberman for insightful discussions that contributed to this manuscript. We would also like to thank Clement Soubrier for curious and helpful discussions whenever asked.

## Supporting information

### S1 Appendix. The special Euclidean group in the plane, SE(2)

#### Definitions

The planar special Euclidean group, *G* = *SE*(2), is the semidirect product of the plane with the special orthogonal group, *SE*(2) = ℝ^2^ ⋊ *SO*(2). An element of *SE*(2) defines a rigid-body transformation of the plane. Once we fix a reference pose and identify it with the identity element, each *g* ∈ *SE*(2) can be read as a position and heading in the plane. We write *g* in terms of a rotational part *R*(*θ*) ∈ *SO*(2) and a translational part **t** = [*t*_1_, *t*_2_]^⊤^, as the 3 × 3 homogeneous matrix

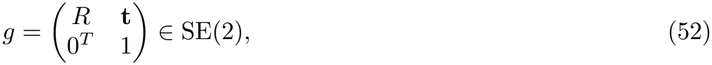

where the operation *g*_1_ ◦ *g*_2_ is matrix multiplication. The special Euclidean group *SE*(2) is a Lie group, meaning that it is both a group and a smooth manifold, with these two structures being compatible. The smooth manifold property ensures that small changes in position or heading correspond to small, well-behaved changes in the resulting pose, which is necessary to define continuous dynamics on *SE*(2). Thinking about the Lie group as a manifold, we can think of the tangent space of the manifold defined at the identity, called the Lie algebra 𝔰𝔢(2) = *T*_*e*_*ℳ* associated with SE(2). This gives us the ability to think about instantaneous movement along the manifold. Given a twist vector [35]

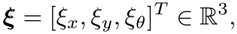

an element *X* ∈ 𝔰𝔢(2) is expressed as

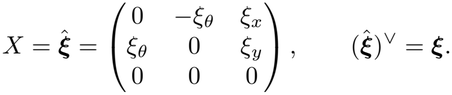

We define ^. : ℝ^3^ → 𝔰𝔢(2) which is called the hat operator, and .^∨^ : 𝔰𝔢(2) → ℝ^3^ which is called the vee operator.

### Exponential and logarithm map

In order to map instantaneous velocities (twists) from the Lie algebra to the Lie group we use the exponential map:

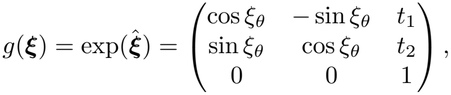

where

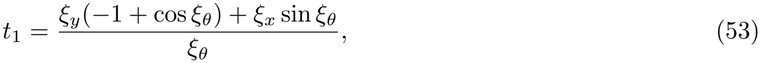

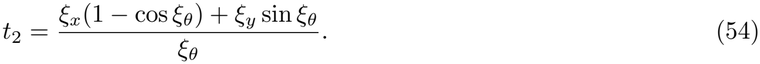

The coordinates (*ξ*_*x*_, *ξ*_*y*_, *ξ*_*θ*_) are referred to as exponential coordinates.

To map from the Lie group back to the Lie algebra, we use the logarithm map. For a group element *g* ∈ SE(2), this is written as

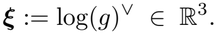

In SE(2), the logarithm map admits a closed-form expression. Writing a group element as

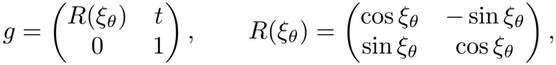

the logarithm map log(*g*)^∨^ gives the exponential coordinates

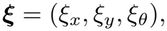

where the translational components (*ξ*_*x*_, *ξ*_*y*_) are defined by

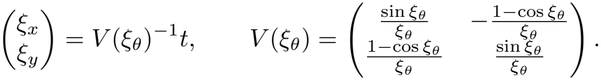

Equivalently,

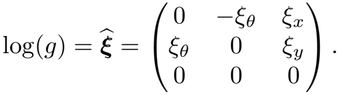

#### Interpretation for LieCAN

A group element *g* ∈ *SE*(2) is a pose, the variable the network represents. A Lie algebra element ***ξ*** is a body-frame velocity, the input the network integrates. One path-integration step is

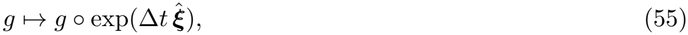

which applies the motion in the frame of the current pose.

### Integration on *SE*(2)

When integrating over SE(2), we cannot use the standard Lebesgue measure on ℝ^*n*^. Instead, integration must be performed with respect to the Haar measure on the group [32]. In coordinates **q** = (*x, y, θ*), the Haar measure is *dg* = | det *J*_*r*_(**q**)| *dx dy dθ*, where

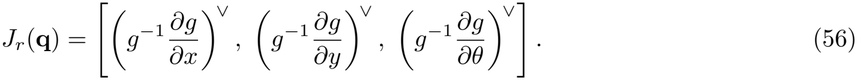

For SE(2) in these coordinates, the translational columns are rotated by *R*(*θ*)^⊤^, so det *J*_*r*_ = 1 [32] and

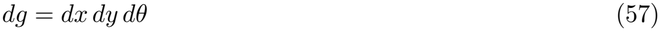

### Lie derivatives

Recall the directional derivative of an analytic function *f* : ℝ^*n*^ → ℝ in the direction **v** is defined as

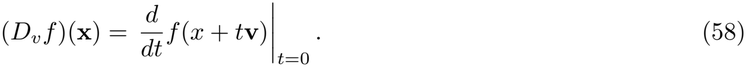

One can show that if 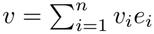, then

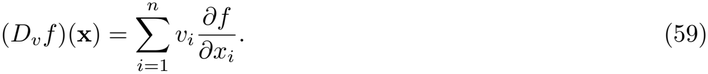

Now we talk about Lie derivatives. Let *X* ∈ 𝔊, the Lie algebra of the group *G*, and take *f* : *G* → ℝ an analytic function. We define two kinds of directional derivatives:

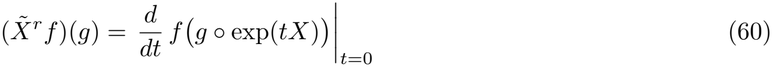

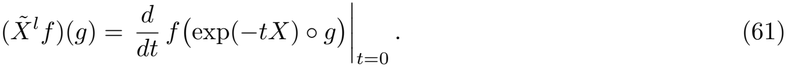

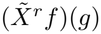 is called the *right Lie derivative* of f(g) in the direction *X*, and 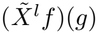 is called the *left Lie derivative*. Similar to the case of directional derivatives in ℝ^*n*^, if we pick *E*_*i*_ as a basis for the Lie algebra, then if 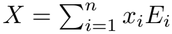,

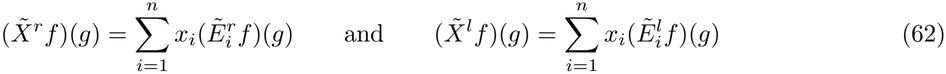

### Taylor series on lie groups

Because Lie groups are analytic manifolds with an analytic group operation, we can compose any analytic curve *t* → *g* ◦ exp(*tX*) with an analytic function f to get a Taylor series. It can be shown that we can represent the function *f* (*g* ◦ exp(*tX*)) as a Taylor series [32] with the form

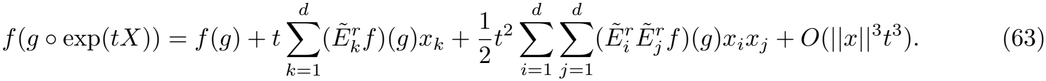

Similarly,

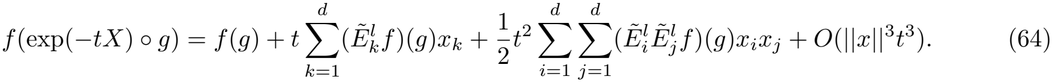

### S2 Appendix. Theoretical derivation of LieCAN’s path integration capability

#### How asymmetric recurrent weights drives the bump flow

We show how the right group offset moves the bump of LieCAN. The argument follows Claudi et al. [28], adapted to *SE*(2). For simplicity, we apply the offset to the postsynaptic neuron *g*, as *W* (*g* ◦ exp(−*δE*), *g*^′^). This has the same peak as the kernel in Eq (9), which offsets the presynaptic neuron *g*^′^, and the two agree to leading order near that peak. We consider a single sub-network without velocity input, and work inside the active region of the bump, where the ReLU *ϕ* is the identity. A stationary bump *s*_0_ then satisfies

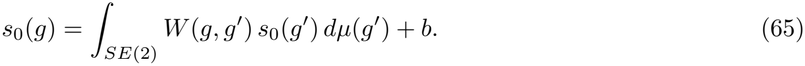

Let *s*_0_ be centred at *g*_0_. A bump moved by *ϵ* along the body-frame direction *E* is centred at *g*_0_ ◦ exp(*ϵE*) and is given by *s*_0_(*g* ◦ exp(−*ϵE*)). If the network moves from *s*_0_ to this bump in time Δ*t*, then to first order in *ϵ*,

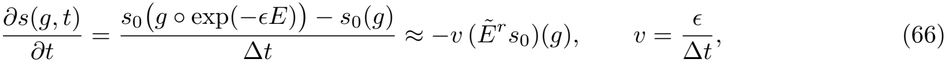

where 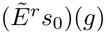 is the right Lie derivative of *s*_0_ along *E* (Sec. “Lie derivatives”) and *v* is the speed along *E*. Multiplying by *τ* and adding the zero term from Eq (65) gives

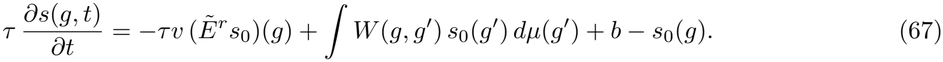

Taking the right Lie derivative of Eq (65) with respect to *g* (the constant *b* drops out) gives

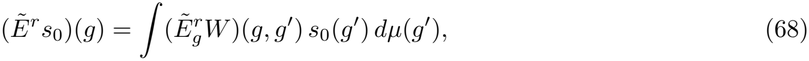

where the subscript *g* indicates that only the first argument is differentiated. Substituting into Eq (67),

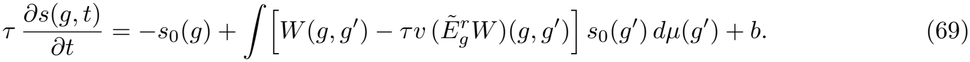

By the first-order Taylor expansion on the group (Sec. “Taylor series on lie groups”), the bracket is the kernel with its first argument shifted by *δ* along −*E*,

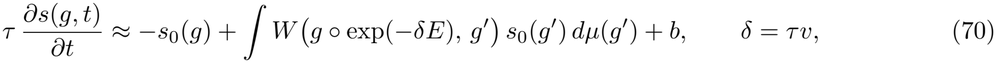

up to *O*(*δ*^2^). This kernel peaks at *g* = *g*^′^ ◦ exp(*δE*), so each active neuron *g*^′^ most strongly drives the neuron displaced by *δ* along *E*. A kernel whose argument is shifted by *δ* along −*E* therefore moves the bump along *E* at speed *v* = *δ/τ*. Because the offset is applied by right multiplication, *E* is a body-frame direction, so the direction of motion at each *g* is set by that neuron’s own heading.

#### LieCAN path integrates in the world frame from egocentric velocity inputs

Each direction *m* ∈ {*x, y, θ*} has a pair of opposing channels. The positive channel has activity 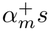 and the negative channel has activity 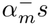, with 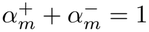. Let

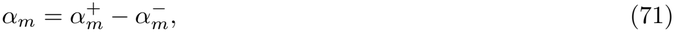

so that 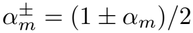. *α*_*m*_ is the activity imbalance within the pair. It is zero when the two channels are equally active, and it is positive when the positive channel dominates. Following the first-order heuristic of MADE [28], we approximate the firing rates of the coupled channels by the independently scaled rates of isolated offset networks. Scaling the feedforward drive of an isolated channel by 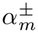 scales its rates by the same factor, so crucially the imbalance can be set by the velocity inputs. We can therefore think of *α*_*m*_ as the imbalance that a velocity input produces in pair *m*. For example, a positive forward velocity *ξ*_*x*_ drives the positive *x* channel more strongly than the negative one, giving *α*_*x*_ *>* 0. *α*_*x*_ increases with *ξ*_*x*_, but its exact dependence on *ξ*_*x*_ is set by the coupling between channels, which the heuristic ignores. Expanding each kernel to first order with the Lie derivative (S1 Appendix), each pair then acts as a single kernel with offset *δα*_*m*_ along *E*_*m*_. We then get the effective interaction through the offset kernels as

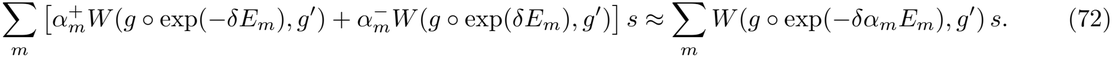

As we established in Sec. “LieCAN model”, each offset weight kernel gives a different offset direction, in this case scaled by *α*_*m*_. Let us call the resulting effective offset vector *v*_eff_, which gives

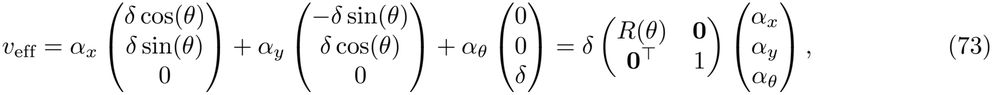

and the bump moves with velocity proportional to *v*_eff_*/τ*, up to a constant factor.

The imbalances *α*_*x*_, *α*_*y*_, and *α*_*θ*_ set the egocentric forward, lateral, and angular velocities. The current heading rotates them into the world frame through *R*(*θ*). This shows that LieCAN’s recurrent connectivity performs the egocentric-allocentric transformation, allowing it to path integrate egocentric velocity signals.

### S3 Appendix. Properties of LieCAN

This appendix proves the properties of LieCAN which the MADE construction [28] requires. We show the LieCAN kernel is (i) left-invariant, which is the analogue of translation invariance in the Euclidean case, (ii) non-degenerate, (iii) symmetric, and for the MADE construction specifically, (iv) inhibition-dominated. We show that *J*_lie_ satisfies (i) to (iii), and that the connectivity kernel built from it satisfies (iv). Since the symmetry in (iii) applies only to the non-offset kernel form, we show that the positive offset and negative offset kernels combine to be effectively symmetric.

Let *G* = SE(2). We identify the Lie algebra 𝔰𝔢(2) with ℝ^3^, so that log : *G* → ℝ^3^ is the matrix logarithm. It is defined for *g*^−1^*g*^′^ with rotation angle in (−*π, π*). Let Σ_*J*_ be a symmetric positive definite matrix. Define

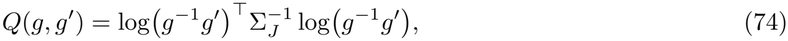

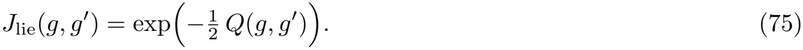

Since 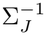 is positive definite, *Q*(*g, g*^′^) ≥ 0. Hence *J*_lie_(*g, g*^′^) ∈ (0, 1]. We prove each property for *Q* and then transfer it to *J*_lie_.

i. **Left-invariance**. For all *h* ∈ *G*, we have (*hg*)^−1^(*hg*^′^) = *g*^−1^*h*^−1^*hg*^′^ = *g*^−1^*g*^′^. Therefore

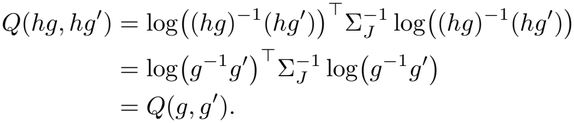

Taking *h* = *g*^−1^ gives *Q*(*g, g*^′^) = *Q*(*e, g*^−1^*g*^′^). The kernel depends only on the group difference *g*^−1^*g*^′^. Since *J*_lie_ is a function of *Q* alone, *J*_lie_(*hg, hg*^′^) = *J*_lie_(*g, g*^′^).
ii. **Non-degeneracy of Q**. We show *Q*(*g, g*^′^) = 0 ⇐⇒ *g* = *g*^′^. Since 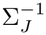 is positive definite, 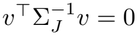 holds if and only if *v* = 0. Further, log(*x*) = 0 holds if and only if *x* = *e*. Therefore

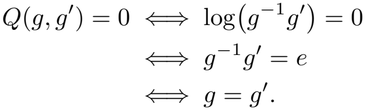

Hence *Q* is non-degenerate.
iii. **Symmetry**. We have *g*^′−1^*g* = (*g*^−1^*g*^′^)^−1^. Since exp(−*X*) = exp(*X*)^−1^, the Lie group logarithm satisfies log(*x*^−1^) = − log(*x*). Therefore

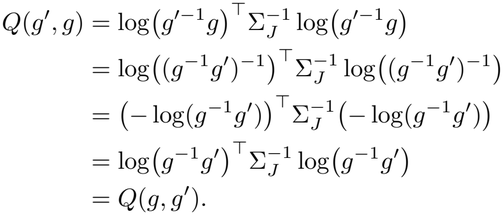

Hence *J*_lie_(*g*^′^, *g*) = *J*_lie_(*g, g*^′^).
iv. **Inhibition-dominated form**. Since *J*_lie_(*g, g*^′^) ∈ (0, 1], the connectivity kernel (Eq (7)) satisfies

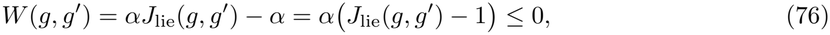

with *α >* 0, and with equality only at *g* = *g*^′^ by (ii). With *α* = *b* = 1, the recurrent drive and bias together give

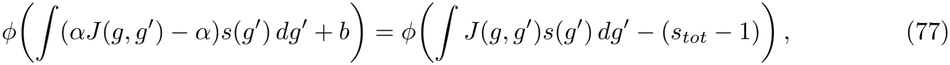

where *s*_*tot*_ = ∫ *s*(*g*^′^) *dg*^′^ is the total network activity. The term (*s*_*tot*_ − 1) acts as a global inhibitory signal that prevents runaway excitation. Properties (i) to (iv) hold for the zero-offset kernel *W*_0_ = *αJ*_lie_ − *α*. The full network instead uses the offset kernels of the QAN construction, which are not symmetric individually. Adapting the argument of [28] to *SE*(2), we show next that, with no velocity input, each ± pair reduces to the zero-offset kernel to leading order, so the full network inherits the properties above.

### Effective symmetry of the combined kernels for LieCAN

Each individual kernel 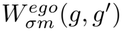 is *not* symmetric in *g, g*^′^: the offset exp(*σδE*_*m*_) is applied to *g*^′^ but not to *g*, so 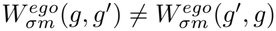 in general. This asymmetry is precisely what allows a single channel to carry a directional drive. However, the QAN construction (Methods) instantiates a ± pair in each direction *m*, and the *pair* determines the static, zero-velocity network.

Let *X*_*m*_ denote the vector field generated by *E*_*m*_, so that for any smooth function *F* on *G* × *G* acting in the second slot,

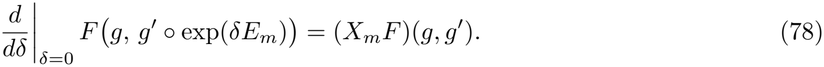

Writing *W*_0_(*g, g*^′^) := *αJ*_*lie*_(*g, g*^′^) − *α* for the zero-offset kernel, a first-order expansion of Eq. (9) in *δ* gives

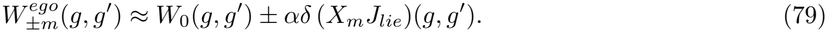

Summing the two opposing-offset channels, the first-order term cancels exactly:

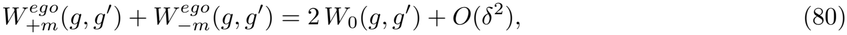

i.e. opposing offset kernels acting on the same state are, to leading order, equivalent to twice the zero-offset kernel acting on that state, similar to the Euclidean case [28]. By (iii), the right-hand side of Eq. (80) is therefore symmetric in *g, g*^′^. Although neither 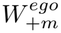 nor 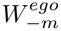 is symmetric on its own, their sum is symmetric up to *O*(*δ*^2^). This symmetry governs the network in the absence of a velocity drive (Methods). Symmetry is a desirable property of any continuous attractor network [15]. With no velocity drive, the full network therefore is up to first order, the symmetric, inhibition-dominated kernel 2*W*_0_ of (i) to (iv).

### S4 Appendix. Hyperparameter selection and computational implementation

This appendix lists the network parameters used in all simulations and describes how the velocity gain *β* and offset magnitude *δ* were selected. Throughout, a *channel* is the translational (*x, y*) or rotational (*θ*) velocity input together with its gain *β* and offset *δ*. In LieCAN both channels drive a single network on SE(2). In Decoupled CAN the translational channel drives the plane network and the rotational channel drives the ring network.

**Table A.** Shared network parameters. LieCAN uses the kernel covariance Σ_*J*_ = diag(4, 4, 1). The Decoupled CAN plane and ring use Euclidean kernels of width *σ* = 2 and *σ* = 1, matching the corresponding diagonal entries of Σ_*J*_.

| **Parameter** | **Description** | **Value** |
|---|---|---|
| *τ* | Neural time constant | 5 |
| *α* | Kernel inhibition magnitude | 1 |
| *b* | Constant excitatory drive | 1 |
| Σ<sub>*J*</sub> | LieCAN kernel covariance | diag(2<sup>2</sup>, 2<sup>2</sup>, 1<sup>2</sup>) |
| *σ*<sub>plane</sub>, *σ*<sub>ring</sub> | Decoupled CAN kernel widths | 2, 1 |
| Δ*x*, Δ*y*, Δ*θ* | Neuron spacing | 0.5, 0.5, 0.25 |

#### Neural time constant *τ*

Following other continuous attractor network models [28], we set the neural time constant to *τ* = 5.

#### Kernel parameters *α* and *b*

For simplicity, and following [28], we set *α* = *b* = 1. With these values the recurrent drive and bias combine as

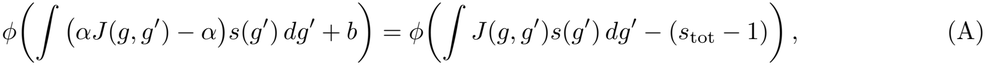

where *s*_tot_ = ∫ *s*(*g*^′^) *dg*^′^ is the total network activity. The term (*s*_tot_ − 1) acts as a global inhibitory signal that prevents runaway excitation.

#### Kernel covariance Σ_*J*_

The covariance Σ_*J*_ of the connectivity kernel sets the width of the activity bump. In all simulations except the banana experiments LieCAN uses

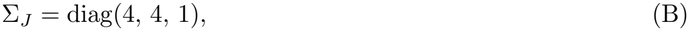

that is, a translational width of *σ* = 2 and a narrower heading width of *σ* = 1, with no cross-terms. Decoupled CAN is matched to the same widths. The plane kernel has *σ* = 2 and the ring kernel has *σ* = 1. The velocity parameters below were calibrated at this covariance.

#### Velocity gain *β* and offset magnitude *δ*

The path-integration response is most sensitive to the velocity gain *β* and the offset magnitude *δ*, so these were selected by grid search rather than set by hand. Each channel of each model was calibrated separately, giving four independent (*β, δ*) pairs: LieCAN translation, LieCAN heading, the decoupled plane and the decoupled ring.

All other parameters were fixed at the values in Table A. For each (*β, δ*) cell, the network was initialized at the origin, allowed to settle, and then driven at a constant speed *v* ∈ {0.01, 0.0125, 0.015, 0.02} with no drive noise. Translational channels received a body-frame forward velocity and were scored on the steady-state decoded planar speed 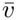. Rotational channels received an angular velocity and were scored on the steady-state decoded |d*θ/*d*t*|. During each sweep the other channel was held at a fixed reference value, however because the drive was purely translational or purely rotational, that channel received no velocity input. The selection objective was the deviation from unit gain,

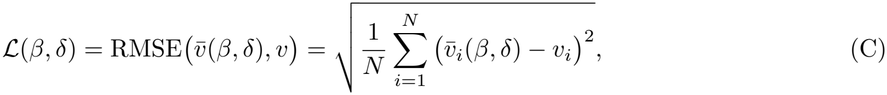

restricted to cells whose input–output curve satisfied *R*^2^ ≥ 0.8 for the linear fit 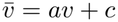. Every cell on every grid met this criterion (*R*^2^ *>* 0.997).

Each channel was tuned in two stages (Fig. A). A coarse 10 × 10 grid in (*β, δ*) was placed around a reference set of (*β, δ*) set by hand, and a refined 10 × 10 grid then spanned one coarse step on either side of the minimum from the coarse sweep. The refined minima are listed in Table B. At the selected parameters the translational slopes are slightly below one (*a* = 0.969 for LieCAN, 0.991 for the plane) and the heading slopes slightly above one (*a* = 1.012 for LieCAN, 1.054 for the ring; Fig. AC).

**Fig A.**
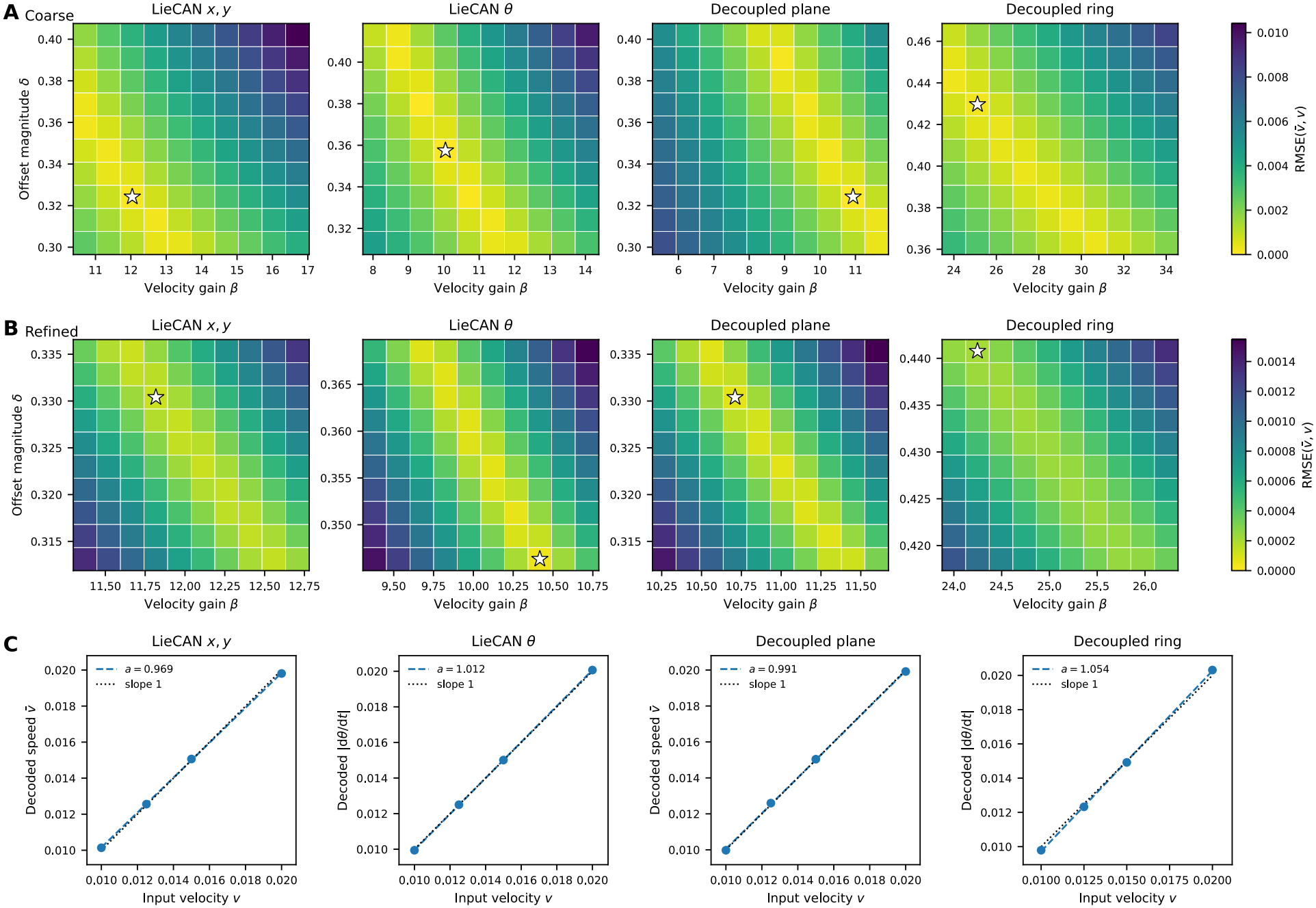
Selection of the velocity gain *β* and offset magnitude *δ*. Each column is one channel: LieCAN translation (*x, y*), LieCAN heading (*θ*), the decoupled plane and the decoupled ring. (A) Coarse grid of 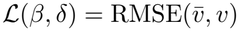. Stars mark the coarse minima. (B) Refined 10 × 10 grid spanning one coarse step on either side of each coarse minimum. (C) Steady-state decoded speed at the selected parameters for the four commanded speeds. The dashed line is the linear fit and the dotted line is the ideal unit-gain response. The standard error of each plateau mean is smaller than the marker.

**Table B.** Selected velocity parameters and fitted linear response. (*β, δ*) minimizing L(*β, δ*) on the refined grid, with the slope *a* and coefficient of determination *R*^2^ of the fit 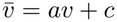. These values are used in the path-integration and bump-stability simulations.

| **Channel** | *β* | *δ* | *a* | *R*<sup>2</sup> | **RMSE** |
|---|---|---|---|---|---|
| LieCAN *x*, *y* | 11.817 | 0.330 | 0.969 | 0.9999 | 1.24 × 10<sup>−4</sup> |
| LieCAN *θ* | 10.417 | 0.346 | 1.012 | > 0.9999 | 4.41 × 10<sup>−5</sup> |
| Decoupled plane | 10.711 | 0.330 | 0.991 | 0.9998 | 6.75 × 10<sup>−5</sup> |
| Decoupled ring | 24.247 | 0.441 | 1.054 | 0.9998 | 2.11 × 10<sup>−4</sup> |

The path-integration and bump-stability simulations use these values directly (Table C, first two rows). The gain-recalibration analysis compares the effective gain directly against the commanded gain under a slow forward walk with weak, noisy turning (Eq (32) in the main text), which differs from the constant, noise-free drive used for the grid search. For these simulations *δ* was kept fixed and *β* was swept for each channel until the plateau effective gain (*t* ≥ 100) was approximately one at commanded gain one (*G* = *H* = *D* = 1). With the resulting values (Table C, last two rows), the mean effective gains over 200 unit-gain trials were 0.999 (translation) and 1.013 (heading) for LieCAN, and 1.000 and 1.003 for Decoupled CAN.

**Table C.** Velocity gains and offsets used in each experiment. Offsets *δ* are the same in all experiments. Bold *β* values were re-tuned for the gain-recalibration simulations.

|  | *β<sub>x,y</sub>* | *β<sub>θ</sub>* | *δ<sub>x,y</sub>* | *δ<sub>θ</sub>* |
|---|---|---|---|---|
| LieCAN, path integration and bump stability | 11.817 | 10.417 | 0.330 | 0.346 |
| Decoupled CAN, path integration | 10.711 | 24.247 | 0.330 | 0.441 |
| LieCAN, gain recalibration | **12.093** | **10.624** | 0.330 | 0.346 |
| Decoupled CAN, gain recalibration | **10.720** | **22.391** | 0.330 | 0.441 |

#### Computational implementation

The per-time-step update of each QAN sub-network requires evaluating the recurrent integral

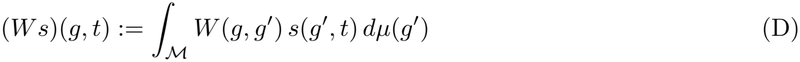

for every neuron *g*, where M is the manifold on which the sub-network is defined. On a discretized lattice of *N* neurons, the naïve cost is *O*(*N* ^2^) in both computation and storage.

The decoupledCAN uses two networks, one on ℝ^2^ (*N*_*x*_*N*_*y*_ neurons per sub-network) and one on *S*^1^ (*N*_*θ*_ neurons per sub-network). Because these lattices are low-dimensional, we evaluate the recurrent integral directly as a dense matrix–vector product, at a per-step cost and storage of 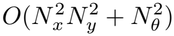.

LieCAN, by contrast, represents the full pose on a single lattice of *N* = *N*_*x*_*N*_*y*_*N*_*θ*_ neurons, for which the naïve *O*(*N* ^2^) cost is intractable at realistic sizes. The LieCAN kernel 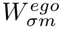 is not globally shift-invariant, because the body-frame offset direction depends on the absolute heading *θ* of the source neuron. However, for a fixed source heading *θ*_*s*_, the kernel is shift-invariant in (*x, y*). We therefore decompose the full convolution into *N*_*θ*_ slice-wise 2D FFT convolutions, one per source heading, and accumulate contributions across headings via a dense *N*_*θ*_ × *N*_*θ*_ matrix multiply in the frequency domain. The resulting per-step cost is 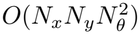, with storage 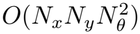.

Table D summarizes the costs.

**Table D.** Storage and per-step computational cost per sub-network.

| **Implementation** | **Storage** | **Per-step cost** |
|---|---|---|
| decoupledCAN (dense) | *O*(*N*<sub>*x*</sub><sup>2</sup>*N*<sub>*y*</sub><sup>2</sup> + *N*<sub>*θ*</sub><sup>2</sup>) | *O*(*N*<sub>*x*</sub><sup>2</sup>*N*<sub>*y*</sub><sup>2</sup> + *N*<sub>*θ*</sub><sup>2</sup>) |
| LieCAN (naïve) | *O*(*N*<sub>*x*</sub><sup>2</sup>*N*<sub>*y*</sub><sup>2</sup>*N*<sub>*θ*</sub><sup>2</sup>) | *O*(*N*<sub>*x*</sub><sup>2</sup>*N*<sub>*y*</sub><sup>2</sup>*N*<sub>*θ*</sub><sup>2</sup>) |
| LieCAN (slice-wise 2D FFT) | *O*(*N*<sub>*x*</sub>*N*<sub>*y*</sub>*N*<sub>*θ*</sub><sup>2</sup>) | *O*(*N*<sub>*x*</sub>*N*<sub>*y*</sub>*N*<sub>*θ*</sub><sup>2</sup>) |

For LieCAN, the (*x, y*) dimensions are treated as aperiodic, with zero-padding to size (2*N*_*x*_−1, 2*N*_*y*_−1) to implement linear convolution, while the heading dimension *θ* is periodic and unpadded. The complexity reduction above assumes a diagonal kernel covariance Σ_*J*_. The non-diagonal covariance used in Sec. “The LieCAN bump can represent pose uncertainty” uses the full *O*(*N* ^2^) computation.

